# The geometry of underwater chirping: insights into signal function

**DOI:** 10.64898/2026.12.30.777477

**Authors:** L Oboti, J Grewe, F Pedraja, H von Drenkmann, W Fleig, S Ayoubi, C Schneck, R Krahe

## Abstract

Brown ghost knifefish, *Apteronotus leptorhynchus*, have been widely used to study social communication in fish. During social encounters, the weak oscillating electric field emitted by these South American Gymnotiformes is often actively modulated in frequency. This phenomenon - commonly referred to as *chirping* - has been considered to represent an attempt to transmit information related to status, territorial ownership, eagerness to fight or mate using a mostly private communication channel. Recently, we drew a link between chirping and sensory probing demonstrating that chirp production is consistently affected by environmental clutter and locomotion, while relying merely on the electric components of social interactions and less on their behavioral context. These findings suggested a probing function of chirps in the context of conspecific electrolocation. Here, we aimed at testing this hypothesis by assessing the correlations between chirp emission and the positional variables of interacting fish. We further tested locomotion-related effects as well as the effect of stereotyped changes in electric field configurations. Estimates of chirp-derived electrosensory input and modeling of electroreceptor responses further show that chirps can indeed convey to the sender spatially relevant information related to the receiver´s position, which supports a role as sensory probes.

## Introduction

Studying animal communication is essential for understanding the inner workings of the brain, the evolution of language, and even the cognitive basis of our own abstract thinking. A major challenge in studying communication lies in identifying the actual content of exchanged information. Most often, meaning is inferred by simplifying behavioral contexts, isolating and analyzing the *signals* emitted, and linking them to likely - but hypothetical - cognitive processes. Even when such correlations are robust, we can never truly know what animals are “saying” to each other, making causal relationships persistently elusive. Most of the time, the best we can do is to infer *intentionality* within sender-receiver relationships, an essential step, but one that still leaves the underlying mechanisms largely speculative. In this context, choosing experimental models, in which signaling and sensory feedback can be precisely quantified, becomes crucial for testing whether signals necessarily serve communicative roles.

Electric fish present a compelling case. Unlike semiochemicals, facial expressions or vocal modulations of other animals - their electric signals (often referred to as *electric organ discharges* - or EODs - after the specialized structure that produces them) provide a direct, quantifiable window into their sensory world, offering a clear reference to behavioral value and sender identity (Crampton, 2019). Signal structure and timing can be mapped on the array of electroreceptors on the body surface and tracked in real time (MacIver et al., 2001; Babineau et al., 2006; Pedraja and Sawtell, 2024; Bazeille et al., 2017; Wallach and Sawtell, 2023), making the electrosensory system an ideal model for dissecting some of the fundamental principles of communication.

Brown ghost knifefish (*Apteronotus leptorhynchus*) are South-American weakly electric fish, belonging to the Gymnotiformes. A few weeks after hatching, they begin to emit a sinusoidal electric field (juveniles 200-400 Hz, adults: 600-1000 Hz, our unpublished data; Kirschbaum and Schwassmann, 2008), which - self-detected through electroreceptors covering the whole fish body (e.g., Carr et al., 1982; Hladnik and Grewe, 2023) - can be used to scan their surroundings or interact with conspecifics. During social interactions, these almost sinusoidal signals often contain frequency modulations (*chirps*) varying in duration and the extent of frequency (FM) and amplitude modulation (AM; e.g., Zupanc et al., 1993; Engler et al., 2000). Correlations of this variation with behavioral contexts has led to inferences on their meaning as either aggressive, courtship or status-related signals (herein referred to as the “communication hypothesis”; e.g., Hupé and Lewis, 2008; Henninger et al., 2018).

Yet, to date - 60 years from their discovery (Larimer and MacDonald, 1968) - the behavioral meaning of chirps is still debated due to the lack of convincing causal evidence. Few attempts have been made to assess causality through playback experiments and the number of studies moving beyond the so called “global features” of chirps (i.e. spatially invariant spectral parameters), to consider the finer grain of their information content, is even lower (Crampton, 2019). This gap stems from the technical challenge of resolving behavior at the sub-second time scale of chirps, testing sender-receiver relations interactively in real-time and handling the large amounts of data associated with them. In our recent work, we attempted to overcome these limitations and we have provided behavioral evidence for the use of chirping in active-sensing: chirping appears to be a short-range signalling behavior (most chirps occur at an inter-fish distance of 30 cm or less) and is broadly affected by locomotion and by the texture of environmental surroundings, more than by the social aspects of the sender-receiver interaction. Whereas the use of chirps at distances far below the reported beat detection thresholds (estimated around 100 cm or more; Knudsen, 1975; Henninger et al., 2018) is compatible with active sensing of the electric field properties detectable within these limits (e.g., electric field asymmetry as an indication of body orientation; Knudsen, 1975; Assad et al., 1999; Babineau et al., 2006), the exact nature of these signals is not clear yet.

In this study, we focus on a comparatively small sample of approximately 17.000 chirps and assessed details of spatial relationships during chirping in real fish interactions and playback experiments. The latter were conducted in static and dynamic conditions, in order to better evaluate motion-related aspects of both senders and receivers. Finally, analysis of a chirp dataset obtained from staged real-fish encounters was used to estimate the electrosensory input mapped on the fish skin (electric images) and the resulting activity of electroreceptors (P-units). Our findings demonstrate that chirping is tied to the geometry of the electric field, and that chirps alter the electric image in a spatially structured way while increasing the discriminability of modelled P-unit responses to the beat. Whether such effect is the primary function of chirps or whether their main role lies in some other form of communication, remains to be explored.

## Results

### Chirping is affected by fish reciprocal positioning during social interactions

Sensory probing is typically spatially directed. During the emission of a probing signal, the subject can be stationary, as when it scans its surroundings holding position, or it can be actively moving, as during attempts to explore the environment, or to reach out for target food items and conspecifics. A first attempt to evaluate whether chirping could be used to obtain enhanced spatial information from conspecifics should therefore include the assessment of the positional parameters of senders and receivers during chirping.

To this aim, we measured chirp-triggered fish locations and body positions in recordings of freely swimming fish pairs interacting across a mesh divider (N = 12 pairs, N of chirps = 1409, tank size: 30 x 80 cm). Synchronous voltage and video recordings were carried out as previously described (Oboti et al., 2025). After manual labeling of chirp timestamps, chirp-triggered video frames were extracted and automatically analyzed to determine the positional information of both sender and receiver fish (**Figure 1A**, see methods for details). Brown ghosts chirped when in close proximity of each other (**Figure 1B**), mostly emitting low frequency chirps (i.e. type 2, **Figure S1A**) and mainly at low frequency beats (with beat frequency equal to the frequency difference of the composing signals, or Δf), confirming previous findings (e.g., Bastian et al., 2001; Oboti et al., 2025; **Figure S1B**).

**Figure 1.**
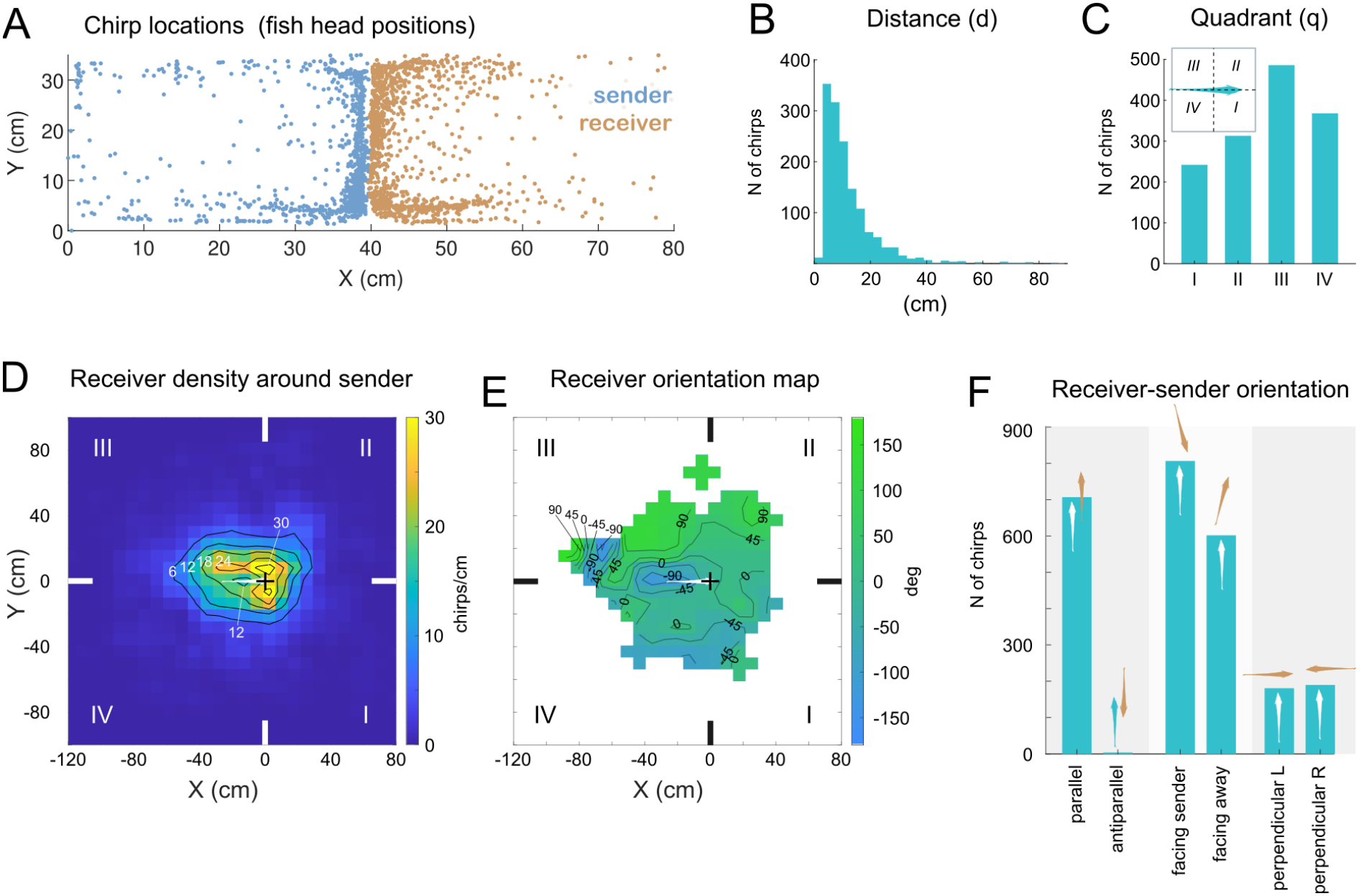
Relative fish positioning during chirping. **A)** Map of chirp locations color-coded based on fish identity: sender fish (blue) and receiver fish (light brown; N = 1409 chirps, of which type 1 = 230, type 2 = 1043, type 3 = 77, rises = 59). Note that sender locations tend to be more tightly localized along the tank walls, at non-random locations. **B)** Head referenced social distance during chirping. **C)** Location of receiver fish, based on the 4 quadrants dividing the cartesian plane centered on the sender fish (Chi-square = 90.3698, df = 3, p < 0.0001). **D)** Density map showing the receiver location around the sender (i.e. the chirping fish). Binning 5 cm, Gaussian smoothing factor 0.7. **E)** Receiver fish orientation map around the sender fish. Color values represent median orientation angles, constrained to a symmetric range between −180° and 180°, while contour lines indicate rounded orientation levels to facilitate interpretation of spatial gradients. The map shows a parallel and anti-parallel orientation bias for receiver locations placed in front of the sender fish (the black cross is the tip of the fish head). On the right and left flanks, at short distance, the receiver is oriented according to positive or negative angles (relative to the sender longitudinal axis, note the hue shifted towards yellow on the sender’s left and blue on the right). More perpendicular configurations are found towards the back of the fish (blue halo around the fish tail). **F)** Chirp categorization based on sender-receiver reciprocal orientation regardless of their distance: parallel (707/1409) and anti-parallel (4/1409) orientation refers to the fish heading direction when the angle between the fish bodies is close to pi integers. The facing direction includes a broader range of orientations and refers to the receiver either facing the sender or facing away (receiver facing sender 807/1409; receiver facing away 602/1409), while perpendicular left or right (L 181/1409, R 190/1409), refers to the -90 or +90 degree angles (classification threshold: Δ = 30°). Unclassified angles (327/1409) are not shown.

More chirps were produced when the receiver fish was located within approximately twice the average body length of the chirping fish (about 30 cm; **Figure 1B**), confirming our previous observations (e.g., Oboti et al., 2025, others). Compared to other chirp types, longer chirps (especially *rises* but, to a certain degree, also *type 3* chirps; for details on chirp classification refer to Oboti et al., 2025) seemed to occur at slightly larger distances. In general, chirps were rarely emitted at distances greater than 20-30 cm (**Figure S2**). Analysis of sender–receiver spatial relationships revealed non-random patterns in chirp production. Chirp counts were higher in the posterior quadrants of a coordinate system centred on the sender’s head (**Figure 1C**); per unit area, however, receivers were most often located in front of the sender (**Figure 1D**, **E**).

Importantly, most chirps were produced while fish maintained a straight body posture (**Figure S1C**), suggesting that chirping was mainly associated with the conspecific interaction rather than the exploration of novel objects, which is typically associated with bent body scans (Bastian, 1999; Lannoo and Lannoo, 1993; MacIver et al., 2001). Receiver orientation during chirp emission varied systematically with receiver position around the sender’s body. As receivers occupied different lateral positions, their heading angles shifted accordingly, producing a continuous spatial pattern rather than a random distribution of orientations. Chirps therefore occurred within a restricted set of sender–receiver geometries (**Figure 1E**).

A preliminary classification of sender-receiver geometries indicated that chirps were most frequently produced when the two interacting fish adopted quasi-parallel orientations (parallel 0° ±30°, antiparallel 180° ±30°). This pattern became much less pronounced when geometries were classified solely according to the relative head and tail positions (i.e. loosening the orientation criterion), indicating that the apparent preference for parallel orientations was the extreme of a continuous relationship between receiver position and body heading rather than a preference for a specific head–tail configuration (see also the map in **Figure 1E**). Perpendicular arrangements were instead comparatively less frequent (angles: ±90°, **Figure 1F**).

These spatial relationships observed during chirping suggest that chirp occurrence may be associated with specific electrosensory configurations generated when receivers occupied more rostral locations around the sender´s fish body (**Figure 1D**, **E**). These “foveal” locations correspond also to domains of the electrosensory field in which the spatial resolution of electrosensory inputs is higher due to higher density of afferent fibers (Carr et al., 1982; Babineau et al., 2006; Sanguinetti-Scheck et al., 2011; Castello et al., 2020; Hladnik & Grewe 2023). However, for spatially diffuse conspecific signals such as EODs, higher rostral receptor density improves detection but provides little fovea-like gain in azimuthal resolution (Ramachandra et al., 2026), suggesting that resolving a nearby conspecific’s position may require additional active mechanisms. The spatial distribution (i.e. distance, position and orientation) slightly differed among chirp types, without any dramatic difference, **Figure S2C**,**D**) indicating that specific associations between chirp type and sender-receiver geometries, if present, may not be easily identifiable in these settings.

### Spatial parameters associated with chirp emission

To formally assess these correlations and better resolve the dependency of chirping on positional parameters, we used a dimensionality-reduction method suitable to deal with a multivariate dataset (i.e. factor analysis for mixed data or FAMD, Pagès, 2004; **Figure 2**). Taking a first look at variable contributions made it clear that distance and direction play a major role in explaining chirp variance (**Figure 2A**). Accordingly, after pruning of redundant or low contributing variables (see methods), these two parameters maintained a high loading, together with chirp type (see variance explained by FAMD1 vs FAMD3, **Figure 2A**). Notably, in the set of variables here considered, chirp type - as a categorical variable - has higher explanatory power compared to similar calculations carried out previously (< 5%, when considering physical features of the fish, sex and behavioral variables; < 20% when considering environment exploration and navigation parameters; Oboti et al., 2025).

**Figure 2.**
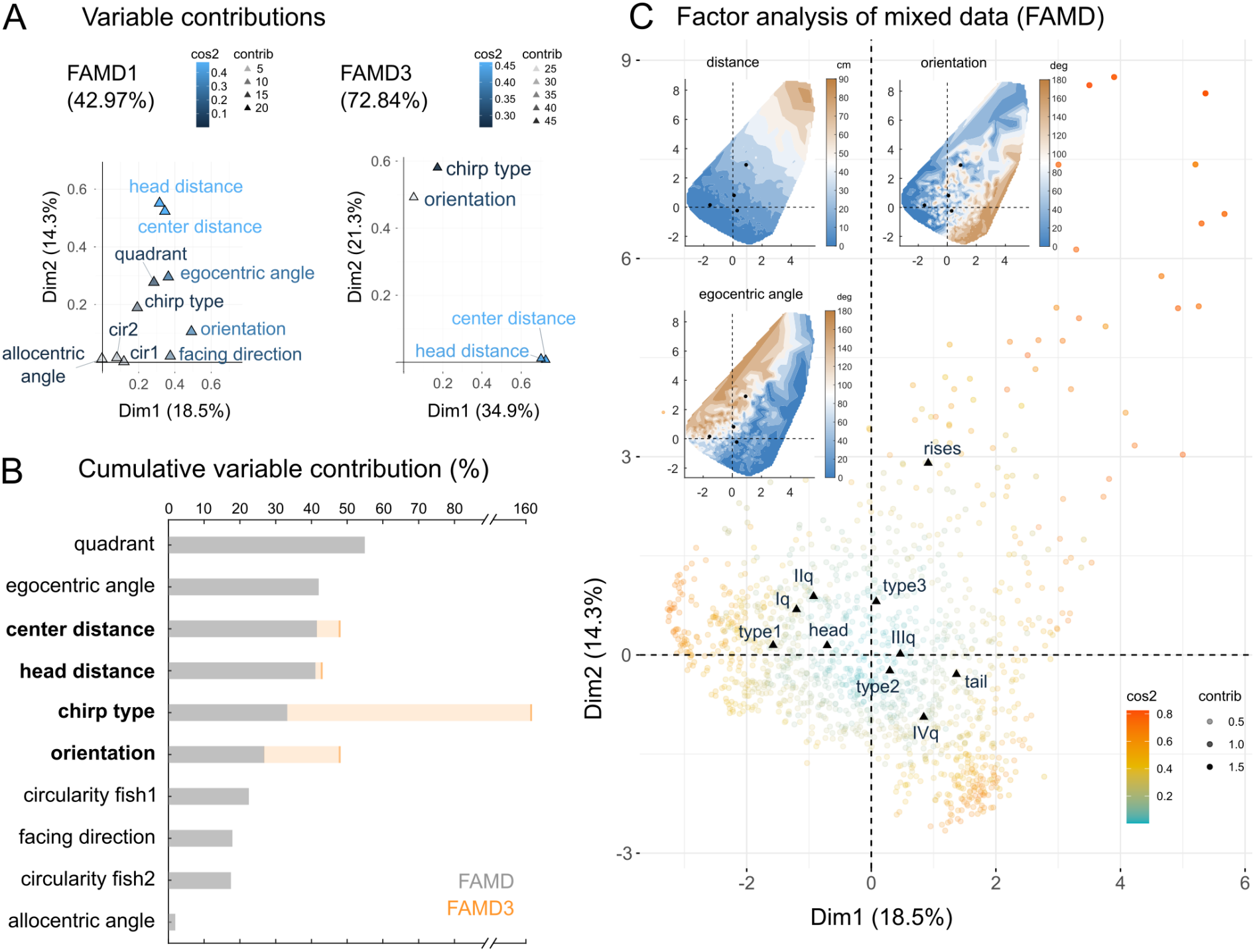
Factor analysis of chirp-triggered positional parameters. **A)** Contribution of the most significant quantitative variables to the total variance in the chirp sample (N = 1409 chirps, same as those in Figure 1; see methods for details). The best represented variables (in light blue) are also those contributing more. Less significant variables are omitted. Triangles indicate the coordinates of the variable centroids, their contribution (“contrib”) is coded by color intensity, whereas the quality of their representation on the transformed coordinates is coded by color hue (“cos2”). **B)** Contribution of each variable on the model dimensions (3). From a first model explaining ca. 40% of the total variance (FAMD), a reduced model explaining circa 70% of the total variance was calculated (FAMD3). This model contained chirp type, egocentric angle and fish body center distance as most significant factors. **C)** Representation of chirps in the transformed coordinates (FAMD4 model). The clustering is based on qualitative coordinates (chirp type). The quantitative variables considered in the FAMD3 model (distance, orientation and egocentric angle) are mapped in the transformed space (insets).

In other words, chirp categorization becomes more meaningful when considered in conjunction with positional variables (i.e. *chirp type* explains most efficiently sample variance; **Figure 2B**). This could also be due to overfitting, since the different analyses had different sample sizes (*behavior* dataset N = 30486, *navigation* dataset N = 7894 in Oboti et al., 2025, current *position* dataset N = 1409). Nonetheless, mapping the location of individual chirps further confirms that, while most chirps are produced at lower distances, *rises* are more widely distributed (**Figure S2B**; see also Oboti et al., 2025). Furthermore, mapping of chirp types on egocentric body angles (i.e. related to locations around the sender fish) shows that chirps appear to be preferentially produced around 90° angular declinations of inter-fish body orientations (see white areas in the heatmaps, **Figure 2C**), although they are all broadly distributed within the 60°-120° range, as shown by representations of the angles categories (**Figure S2C**). Last, the relative distance (calculated from the origin of the transformed coordinates) of chirp type centroids mapped according to sender-receiver distance (first inset), suggests a possible difference of chirp range, particularly evident between type 1 chirps and rises. Chirp-type dependent orientation-related effects may be present as well, especially between type1 and type2 chirps (other insets, **Figure 2C**). Altogether these results confirm a significant correlation between relative fish body orientation and chirp emission.

### Effect of dipole field range and orientation on chirping

Analysis of fish-pair recordings suggested a spatial bias in chirp emission, and dimensionality reduction of the main variables involved further supported this pattern. Yet, it remained unclear whether the observed sender-receiver configurations associated with chirping reflected constraints imposed by the recording arena as opposed to actively chosen spatial relationships. As mentioned, most chirps are emitted with the sender’s body relatively straight (**Figure S1C**), but it is unclear whether or not the sender responds or adapts to the receiver´s orientation. Moreover, although chirping is known to occur predominantly at close range (e.g., Oboti et al., 2025; Zupanc et al., 2006; **Figure 1B**), in these recording settings (limited tank size), perceived EODs generally remain well above detection thresholds, limiting the sensory conditions for testing a potential role of chirps as probing signals.

To address these points, we investigated the spatial features of chirping further using stationary playback EOD mimics in larger tank environments (160 x 50 cm). Because EOD signal detection relies on active sensing, to separate the effects of active and passive distancing, in a subset of recordings, fish were left to swim freely in the enclosure (*active condition,* N = 10 fish). This condition was used as a baseline to evaluate subsequently the effects of positioning EOD sources at varying distances (range 0-140 cm) while holding the fish in a confined circular space (*passive condition,* N = 11 fish). In both experiments, three different playback electrode orientations were tested (**Figure 3**).

**Figure 3.**
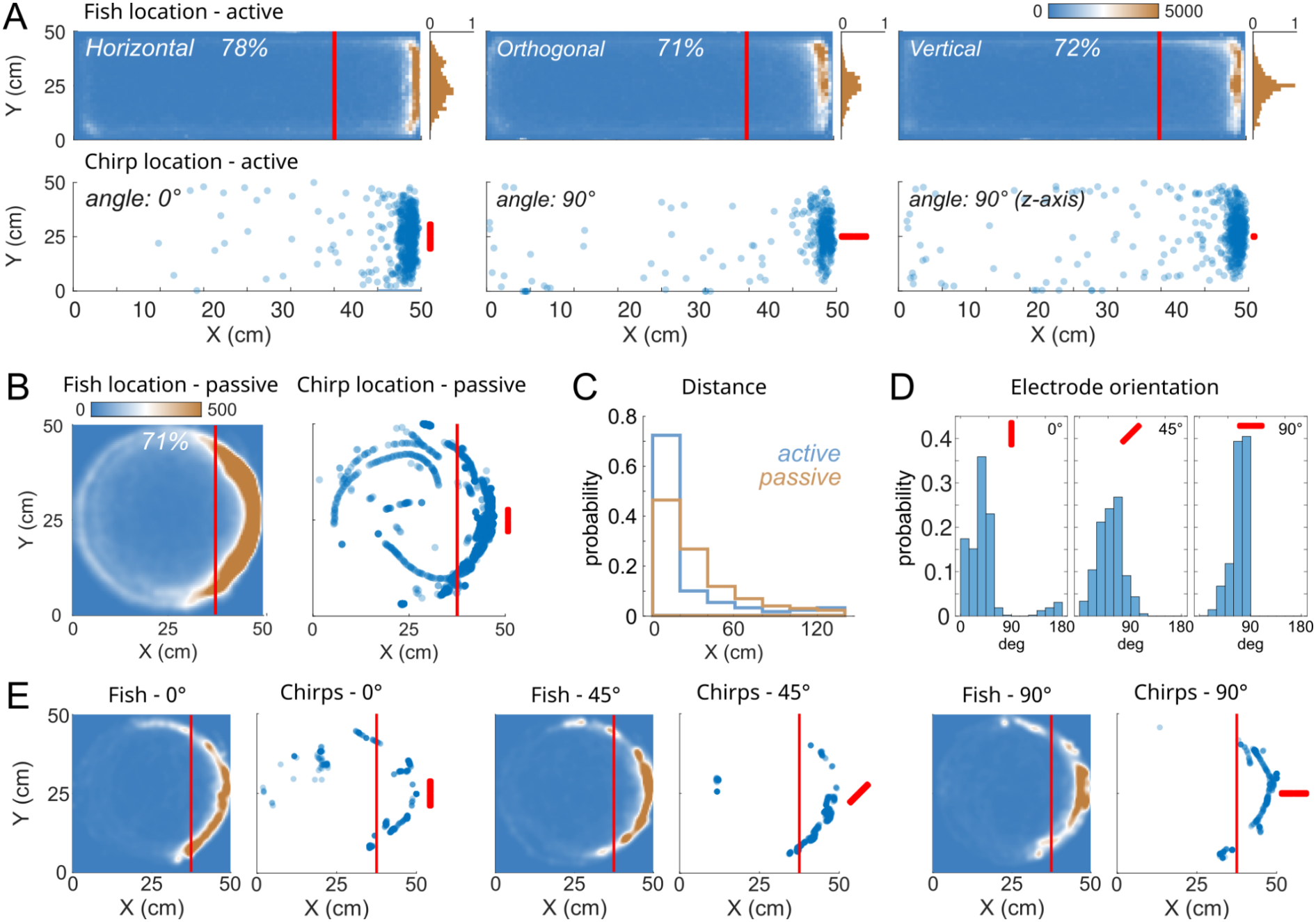
Effect of EOD source positioning on chirping. **A)** Effect of EOD source distance during active exploration of an EOD source. Playback electrodes are placed behind a mesh barrier on either side of the tank (the active one is always on the right in these maps), at different dipole orientations. Fish tend to maintain the same position while exploring the EOD mimic (parallel to the short tank wall), possibly in an attempt to remain parallel to the dipole axis or due to an interest in its head-tail regions (in this case symmetrical), as shown by the normalized distribution histograms of fish locations (in red, on the right side of the maps) for chirps emitted towards differently oriented playback electrodes (N = 1765, of which type 1 = 626, type 2 = 813, type 3 = 274, rises = 52). The red lines mark the 25% distance quartile. The percentage of fish presence confined within this area is indicated on each map. No significant differences in chirp numbers were detected. The heatmaps were calculated using data pooled from all recordings of a given category. **B)** Passive distancing of EOD sources is evaluated in a circular enclosure from which EOD mimics are detected at different distances through a mesh barrier on the side (N = 5969 chirps, of which type 1 = 1927, type 2 = 3128, type 3 = 394, rises = 520). **C)** Comparison of chirping distance in active and passive condition. Distance values in cm are: 0, 20, 40, 60, 80, 110, 140. **D)** Fish body orientation towards electrodes during playbacks (distance = ∼0-2 cm) suggests that fish tend to hold a slightly sideways position of 20°-30° relative to the vertical Y-axis of the tank (medians for all chirps, fish angles 27.27°, 19.33°, 29.54° for electrode angles of 0°, 45°, 90°, respectively). The histograms show angles measured between the playback dipole and the fish longitudinal body axes. **E)** During playback, the spread of fish locations depends on the angle of the playback electric field. The color scale of the fish position plots has a maximum value of 200 (detections per sq. cm). A trend for an increase of chirping at larger angles (45, 90) was observed only in male subjects (Friedman test, post-hoc comparisons 0° vs 90°, p < 0.05).

A first comparison of chirping in active and passive distancing conditions reveals a clear preference for short-range emission: when able to control their distance from an EOD source, fish predominantly chirp at very close ranges (ca. 70% within 0-10 cm, **Figure 3A**, **S3**) confirming also our previous observations (**Figure 1B**, **2C**). The occurrence of chirping at larger distances (20-30 cm) was observed only in the second case (**Figure 3A-C**, for a chirp type comparison, see **Figure S3** and **S4**).

Regarding their orientation relative to the playback dipole, most times a preference for the frontal and lateral side was noted (ca. 20-30°), regardless of dipole orientation (**Figure 3D**). Importantly, the span of the fish scanning movements decreased as a function of detectable field intensity (i.e. determined by the extent up to which the axial component of the dipole was directed towards the fish), resulting in a higher and narrower density of fish locations in the close proximity of the EOD source (**Figure 3A**). This effect was particularly evident adding intermediate angles between 0° and 180° in the second set of recordings (**Figure 3D**).

Interestingly, compared to the overall swimming activity (i.e. fish location density), chirp location was particularly affected by dipole rotations and almost centered around the area of maximum field intensity.

This was more evident for larger chirps, types 1 and 3, while type 2 chirps seemed more ubiquitous. Rises were produced more often in the pauses between trials (inter-trial intervals, ITIs) or at complementary locations, if compared to other chirp types (i.e. where EOD intensity was lower), confirming the idea of this chirp type being used in response to weak or suddenly absent signaling (**Figure S3**, **S4**).

In summary, brown ghosts are mostly chirping at very close range (i.e. 0-10 cm). It follows that, although chirp-based interactions over larger distances have been reported (e.g., Knudsen, 1975; Henninger et al., 2018; Oboti et al., 2025), chirping is unlikely to serve merely as a mechanism for beat detection (in which case, chirp rates should increase with distance, within beat detection limits). Instead, chirping likely supports the processing of beat-related features that are detectable or behaviorally relevant within a single body length. Notably, among the field parameters known to vary within this range, dipole orientation is a good candidate for being a key determinant of chirping (Knudsen, 1975), as suggested by the findings reported so far.

Together, these results further support the idea that the topology and orientation of the quasi-dipolar electric field generated by brown ghosts are key determinants of chirp positioning.

### Continuous sampling of dipole orientations delineates salient electrosensory domains

The measurements conducted so far, although good enough to reveal consistent effects of body positioning on chirping (**Figure 1**, **2** and **S2**, **S5**), were only snapshots taken within a larger range of sender-receiver configurations. In fact, during active sensing, probing is adaptively adjusted within a continuously changing sensory Umwelt, contingent on changes in the animal’s position, orientation, and distance relative to its surroundings.

To provide a more complete and standardized sampling of sender-receiver body angles, while trying to assess the effect of electric field orientation in a more controlled setting, we exposed brown ghosts to EOD mimics produced by electrodes moving along a circular trajectory (N = 8 fish). Circular motion was either centered around the fish (egocentric) - using dipoles oriented either radially or tangentially - or around the dipole axis (allocentric). In both cases, fish were confined to a mesh tube (see methods). Rotation velocity was constant and relatively low: 10 cm/s for egocentric rotation, and circa 20°/s at 30 cm distance for allocentric rotation, corresponding to a linear velocity of approximately 10 cm/s and 10.5 cm/s, respectively, both well withing the range of brown ghosts average swimming speed.

Analysis of chirp data obtained from these recordings confirmed that chirp emission is strongly biased at very specific locations around the fish, during egocentric electrode rotations (**Figure 4A**, **B**). In particular, while radially oriented dipoles elicited stronger chirp responses when placed in front of or sideways of the fish, tangential orientations triggered an almost specular pattern, with more prominent responses at lateral locations. Allocentric rotations, instead, resulted in more heterogeneous patterns (**Figure 4C**).

**Figure 4.**
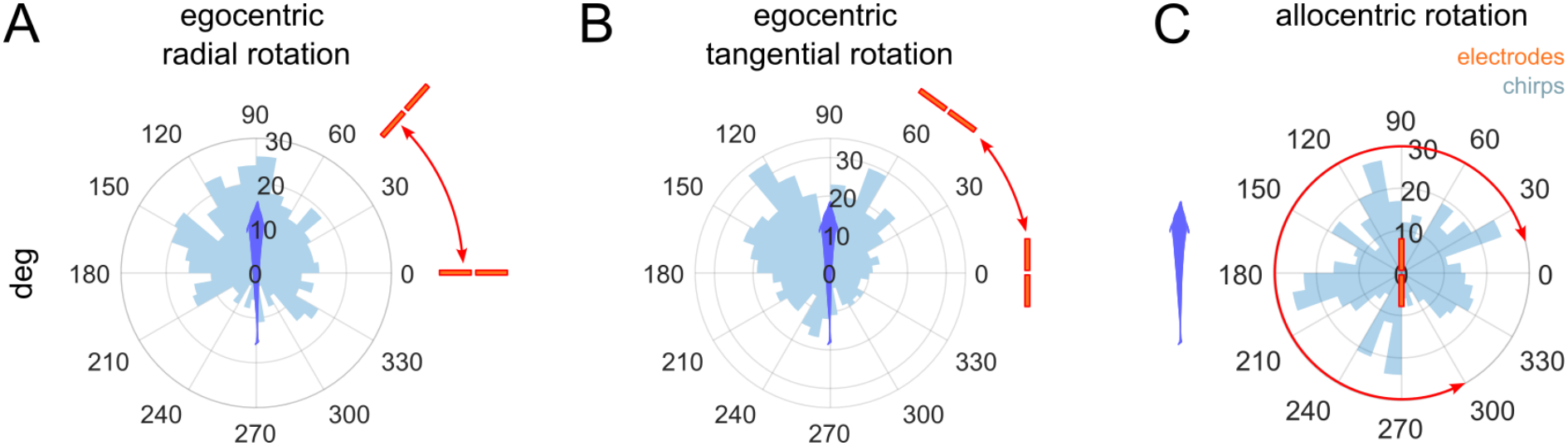
Chirp emission in relation to egocentric and allocentric rotations of the EOD source. **A)** Recordings of confined fish responses to radially oriented rotating electrodes. Chirping is biased towards electrode positions corresponding to the fish head and flanks (N = 1572 chirps, of which type 1 = 285, type 2 = 1091, type 3 = 148, rises = 48). **B)** Using tangential orientation, the bias shifts away from directly frontal to more lateral positions. **C)** Rotation of the dipole around its own axis, placed ∼25-30 cm away from the fish (on either side), does not have a clear effect on chirping. The bias at specific angles is caused by repetitive chirping patterns, rather than specific angles. Electrodes are represented in red, while chirp counts are shown in light blue.

The patterning of chirps during egocentric rotations appeared to be slightly different for different types of chirps: larger chirps (type 1 and 3) were localized more towards anterior positions, while smaller chirps (type 2 chirps and rises) were more broadly distributed around the fish body, matching both anterior and posterior playback locations (**Figure S5**). Although these motion patterns were intended to illustrate rather than replicate natural behaviour, they allowed the spatial effects of movement to be resolved more clearly by keeping electrode positions standardized and reducing the variability inherent to natural interactions (see also **Figure S2**). Since playback electrodes in this second experiment did not get as close to the chirping fish as they could in the previous round of static recordings (**Figure 3**), these results may be an underestimate of more natural signaling behaviors. Nonetheless, they do confirm a systematic dependence of chirping on electric-field orientation and support a functional link between chirps and the elaboration of sensory cues arising from dynamic electric field orientations. Overall, these observations raised the question of whether changes in the electric sensory scene precede and elicit chirping and whether this response is associated with specific spatial scales of sensory processing.

### Changes in field orientation trigger adjustments of fish position and chirps

Addressing the first point, we predicted that, if orienting in an electric field were the cause of chirping, forced and stereotyped changes in field orientation would reliably trigger positional changes as well as chirp emission. To test this idea, brown ghosts (N = 9) were recorded in a circular enclosure (50 cm diameter) placed in a larger aquarium, while receiving playback EODs from two perpendicularly oriented dipoles on the tank bottom. The dipoles were activated intermittently, with only one active at a time for 60 s segments, each considered a single trial. This arrangement allowed us to test chirp-orientation biases in recording settings in which the only abrupt directional changes were those caused by the switching dipoles and, potentially, the fish’s own movement (**Figure 5A**). Analysis of fish locomotion patterns showed a clear preference for the poles of the active playback source (**Figure 5B**).

**Figure 5.**
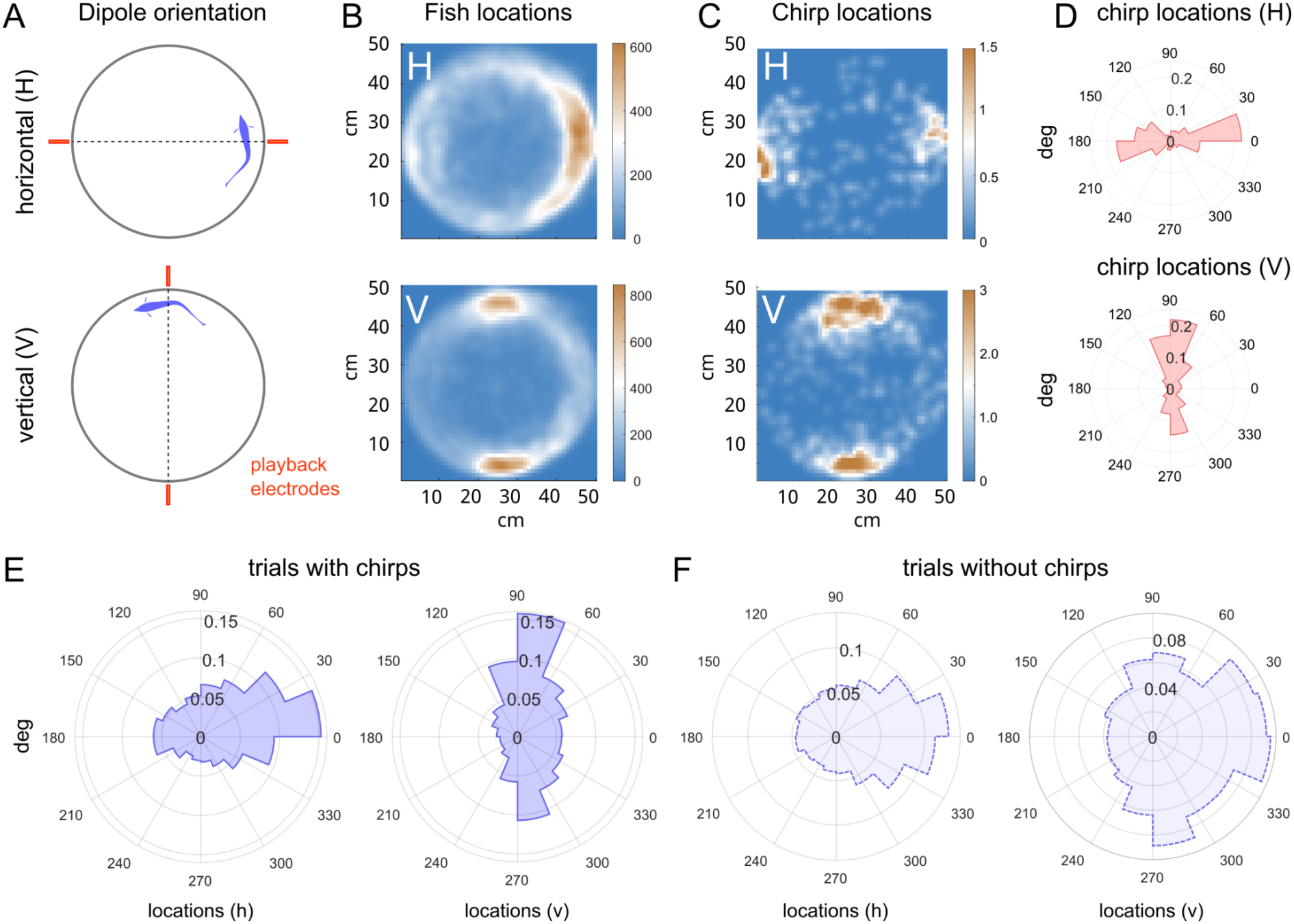
Responses to orthogonally alternating playback dipoles. **A)** Schematic diagram illustrating the experimental setup: playback EOD mimics are emitted through two orthogonally oriented dipoles placed outside a small acrylic enclosure (50 cm diameter) suspended over the bottom of a tank through 2 mm spacers (see methods for details). **B)** Heatmaps of the fish locations relative to trials in which horizontal (H) or vertical (V) dipoles were active. **C)** Locations of chirps during the same trials (N = 1303 chirps, of which type 1 = 517, type 2 = 593, type 3 = 78, rises = 115). Data are pooled across 9 trials. **D)** Histograms showing the angular distributions of the chirps shown in C. **E)** Polar histograms showing the positioning of the fish during trials in which the fish chirped compared to trials without chirping (**F**).

Chirping behavior was similarly localized and even more narrowly distributed along the dipole axis (**Figure 5C**, **D**). Both patterns were reminiscent of electrotactic behaviors already documented for passive electrolocation in other Gymnotiformes (Shieh et al., 1996). Overall, brown ghosts had the tendency to remain perpendicular to the dipole axis of the playback mimic, roughly in correspondence with the current lines of maximum intensity (Shieh et al., 1996). Sorting the trials based on whether chirps were produced or not further revealed that fish localization was more narrowly aligned with the dipole axis when chirps were present (**Figure 5E**, **F**). Although the EOD emission by the two dipoles was alternating with no interruption (except for a 2 s fading segment at the onset and the end of the signal, see methods), a good amount of chirps were produced immediately after the direction change of the dipole (i.e. the switch of the active dipole), indicating that chirping was a reaction to it. A second and slower bout of chirping was concentrated in the second half of the playback, when the new dipole orientation was already detected and the fish might try to investigate the new location more intensely. This roughly bimodal distribution was variable across chirp types, in part due to differences in their relative abundance, but also potentially due to type-specific differences (**Figure S6**).

Notably, peaks in rise emission occurred around the direction switch, either immediately before or after it. This occurred when the signal became less detectable, during the brief fading transitions between playbacks, and consistent with previous observations suggesting that this chirp type may often be a response to a sudden signal loss (e.g., Kolodziejski et al., 2007; Oboti et al., 2025).

Collectively, these results indicate that changes in electric field orientation can elicit chirping. It still remained unclear whether the relevant field changes were externally imposed or instead generated by the fish’s own movements. To inquire into this, we assessed chirping under conditions in which changes in field orientation were only self-generated by the fish while swimming within a stationary field, and in response to different constraints applied on the fish swimming trajectory.

To this aim, we exposed fish to playback from dipoles that could be reached either across an open space or through a meandering maze-like path (**Figure S7A**). The idea was to force fish to a turn-taking trajectory while approaching spatially static external EOD sources. What we found was a higher concentration of chirps in turn-taking areas (maze-area) when compared to tank regions with no obstacles (open-space areas, **Figure S7B**).

These findings suggest that chirping is reliably associated with changes in self-orientation, further narrowing the sensory conditions underlying the orientation-dependencies described above. Interestingly, adding to EOD mimics a white noise band covering almost entirely the FM range of the most frequent chirp type (i.e. type 2), did not disrupt either locomotor behavior or orientation, but - in a few instances - significantly altered chirp type emission (**Figure S7C**, **D**). Together, these findings suggest that chirps may be differentially recruited under conditions of reduced signaling efficiency (perhaps even interchangeably), whether due to passive or active field orientation changes, which may be particularly evident in noisy and cluttered environments (Oboti et al., 2025).

### Orienting through clutter to define the spatial scale of chirping

The results so far show that chirping is strongly influenced by spatial parameters (**Figure 1-3**) and by changes in the receiver´s body position within the perceived electric field (**Figure 4**, **5**). From this, we can deduce that chirping is associated with changes in the sensory scene, but we still do not know either the scale or the nature of the relevant spatial features. To fill this gap, In the next experiments, we used an environmental variable known to affect chirping (i.e. environmental clutter: plastic tubes and plants; Oboti et al., 2025) to distinguish between broader changes in the external EOD caused by partial occlusion and finer, more localized distortions generated when the fish moves through nearby objects. To this aim, we recorded brown ghosts (N = 13) in a large enclosure similar to the one used earlier (**Figure 3A**) and exposed them to a moving playback dipole, detectable behind a mesh divider positioned on the longer side (**Figure 6A**).

**Figure 6.**
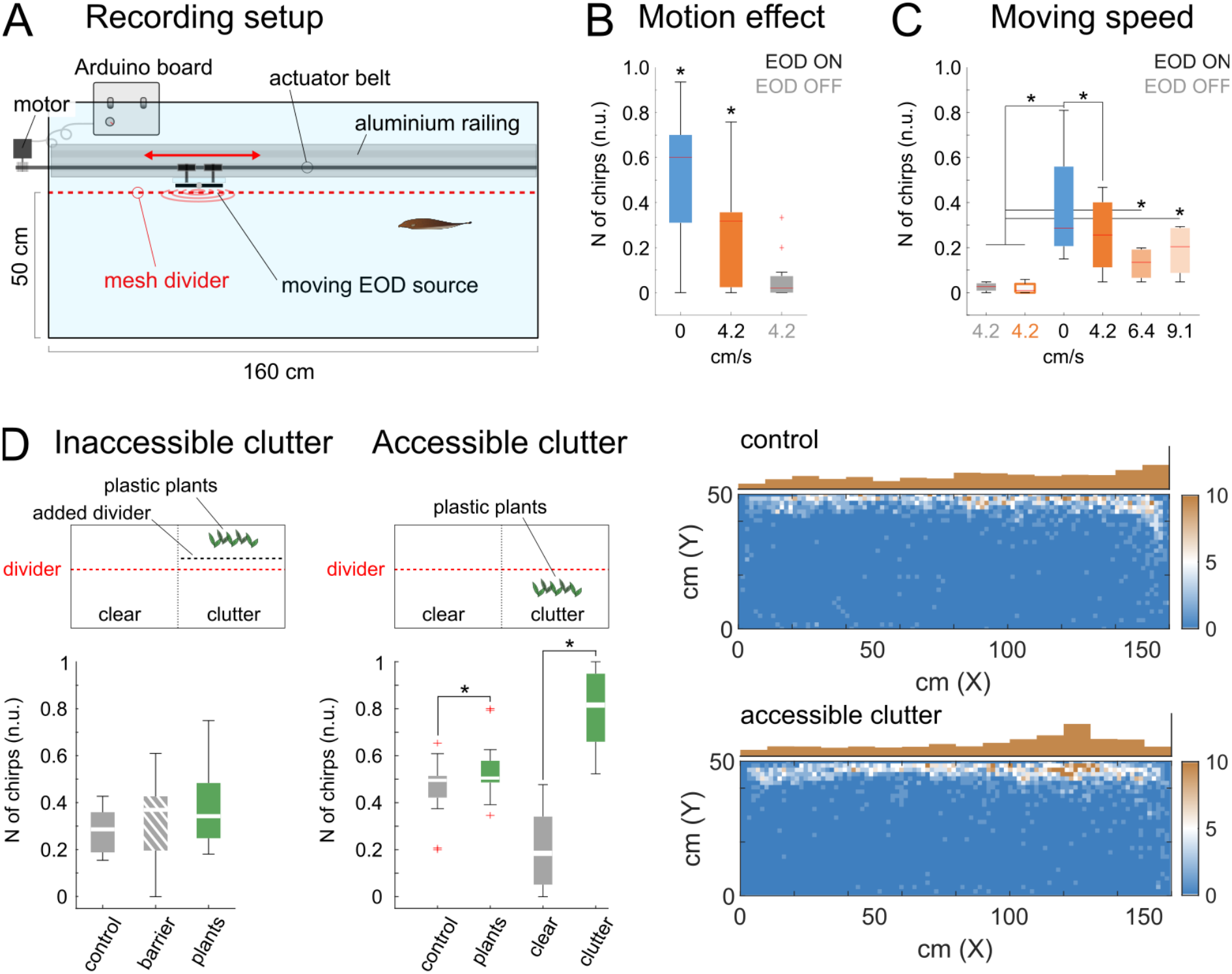
Chirp production depends on motion and accessibility to clutter. **A)** Experimental setup: fish are freely swimming in a 50 x 160 cm tank enclosure, playback stimuli are detected through a mesh wall along the long upper side (located either left or right with equal chance), playback electrodes are moved by an arduino-based linear actuator. **B)** Comparison of normalized chirp counts in response to static (0 cm/sec) or moving (4.2 cm/sec) EOD mimics. A silenced moving electrode was used as control (grey). Friedman’s p = 0.001, 0 vs. 4.2 = 0.027, 0 vs. 4.2-OFF p < 0.001, 4.2 vs. 4.2-OFF p = 0.002. **C)** Effect of EOD mimics moving at different speeds. Note that playback motion in presence of light does not trigger chirping (open orange box), similar to using silenced electrodes. Increasing movement speed decreases the amount of chirps produced. Friedman p = 0.016, 0 vs. 4.2 + light p < 0.001, 0 vs. 4.2 no EOD p = < 0.001, 4.2 vs. 4.2 no EOD p = 0.004, 4.2 vs. 4.2 + lights ON p = 0.001, 9.1 vs. 4.2+lights ON p = 0.005, 6.4 vs. 4.2 lights on p = 0.019, 9.1 vs. 4.2 no EOD p = 0.014, 6.4 vs. 4.2 no EOD p = 0.046. **D)** Chirping in response to inaccessible (i.e. behind the mesh barrier) or accessible clutter (i.e. on the fish side of the barrier, within the enclosure). An additional piece of barrier material, of the same size as the cluttered area (i.e. ∼40 cm), was used as a control. Control vs. plants: Wilcoxon, p = 0.012. Plants: clear side vs. cluttered side, Wilcoxon, p = 0.002. The heatmaps on the side show the location of chirps in the accessible clutter condition, compared to control (i.e. no clutter). The slight right bias of fish locations in control conditions - although not significant - was probably due to the presence of a door near the opposite side of the tank or minor thermal gradients within the large tank. Chirp counts: N = 3131 chirps, of which type 1= 901, type 2 = 1403, type 3 = 724, rises = 103.

Clutter was added either within or outside this recording area (on either side of the barrier) limited to one half of the recording area only. Since we knew the dipole would have reliably elicited directed approach in all subjects regardless of environmental objects, we used this configuration to selectively affect either the fish swimming activity or the playback EOD (depending on which side of the barrier the clutter was placed), thereby distinguishing between field distortions generated as the fish moved through nearby objects and broader changes caused by partial target occlusion as the moving dipole passed through the same material.

The two conditions also differed in the spatial scale of the resulting electric field changes. Because electric field structure depends on the spatial arrangement of the source and surrounding objects (e.g., Knudsen, 1975; Babineau et al., 2006), clutter placed along the fish swimming path was expected to generate localized, heterogeneous distortions as the fish approached and moved past the objects, whereas inaccessible clutter along the dipole trajectory was expected to alter the EOD field over a broader range as the dipole moved through the objects.

A first assessment of motion-related effects revealed that chirp rates were inversely correlated with dipole velocity (**Figure 6B**, **C**), suggesting that the introduction of structured spatial information associated with motion (e.g., MacIver et al., 2001; Roach et al., 2011; Schellekens et al., 2016; Pedraja et al., 2018) may have affected chirping output. Since the playback dipole was moving at speeds lower than the fish average swimming velocity (5-10 cm/s), brown ghosts could easily catch up with it, indicating that the lower chirping rate at higher velocities was unlikely to result simply from an inability to detect or approach the moving playback.

Further evaluation of the effects of environmental clutter on chirp emission showed a substantial increase, but only when the added objects were directly accessible to the fish and when the fish was swimming directly through them (**Figure 6D**). This indicated that clutter-induced effects on chirping cannot be explained simply by the partial sensory occlusion of the target but must also have something to do with self-generated fine-scale distortions of the electric field generated as the fish orients through nearby objects. Neither accessible nor inaccessible clutter had any detectable effect on the distribution of particular chirp types (**Figure S8**). Altogether, these findings further support a link between chirping and changes in the spatial structure of the electric field generated during movement, suggesting associations with the processing of fine-scale electrosensory distortions during active-sensing.

### Chirping effects on beat processing and discrimination

Our results so far clearly indicate that changes in perceived field orientation can elicit chirping, but what does this imply from a sensory perspective? A useful way to visualize the effects of beats and chirps on the electrosensory system is through electric images (EIs), which represent the point-to-point current flow across the electroreceptor surface on the fish skin at any given moment of the EOD cycle. This allows not only to spatially represent EODs and their modulations, but also to compare the net current flow observed across different sensory contexts. In our case, if chirps are actively produced to adjust electrosensory input while navigating through different sensory scenes, their effect should be detectable at the level of electric images.

We previously used this approach to demonstrate, through theoretical simulations of a limited set of stereotypical body postures, that chirp-induced current flow can relay spatial information, particularly well detectable by the sender (Oboti et al., 2025). Building on this, we now extend these calculations to include natural chirps and empirically measured positions of interacting fish (**Figure 1**), with the aim of detecting and measuring chirp-induced effects in more naturalistic settings. Because chirp-triggered body postures and reciprocal positions vary continuously across interactions, we asked whether this variability gives rise to spatial structure in the resulting EIs in consistent patterns, and whether such changes improve detectability.

As a first step, we quantified EIs resulting from simulated social encounters (**Figure S9**). Modelling of the resulting chirp-triggered electric images indicated that in theory all chirp types, to varying extent, generate spatially structured changes in the EI, if compared to plain beats with no frequency modulations (**Figure S9**; Oboti et al., 2025).

Measurements of this effect on EIs generated by real chirps indicated it is distance-dependent, it is broadly limited to a 30-40 cm radius (**Figure 7A**) and, within this range, in the majority of cases (i.e. 417/631, ∼66%), it is also significantly more pronounced for the sender than the receiver fish (**Figure 7B**). This distance therefore sets the range within which, if the *probing hypothesis* holds (Oboti et al., 2025), chirps may allow changes in relative positioning to be resolved through electroreceptor activity in a chirp-type dependent manner (i.e. to function as sensory probes). From an electrosensory perspective, this means that chirps potentially convey more spatial information to the sender within a distance of 1-2 fish body lengths (**Figure 7B**; Oboti et al., 2025), which matches the range at which most chirps are emitted (**Figure 1B**).

**Figure 7.**
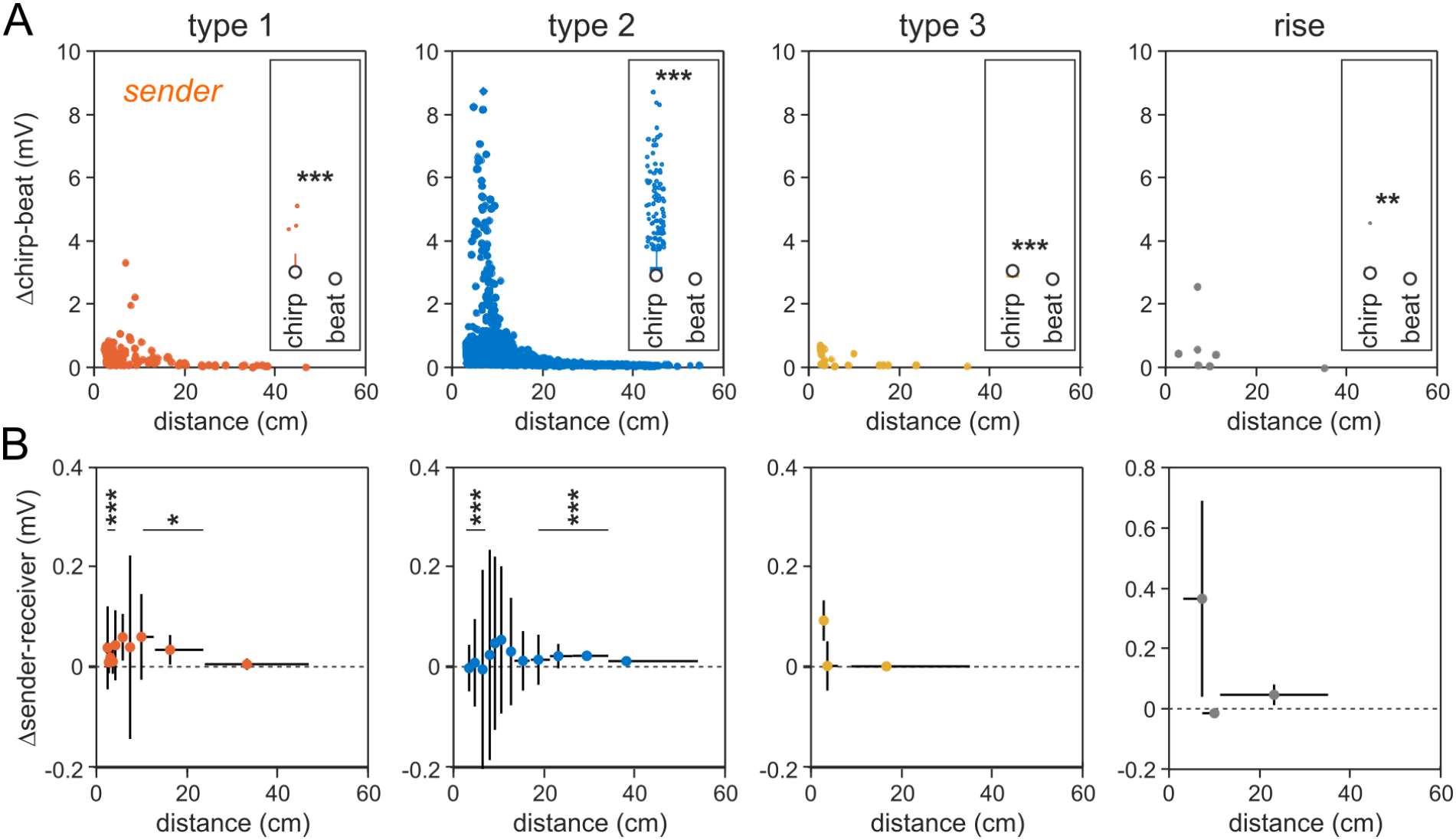
Cumulative distance-related effects of chirping on electric images. **A)** Net effect of chirps on electric images represented across different distances for different fish orientations and EOD frequencies, represented as the sum of the voltage integral (area under the curve, AUC) over time (measured throughout the beat) due to chirps across the entire body (835 nodes, see methods for details), compared to carrier beats alone (N = 1132 chirps of which type 1 = 130, type 2 = 971, type 3 = 23 and rises = 8). Black asterisks indicate statistical significance (Kruskal-Wallis test: p < 0.00001 for chirp types 1–3, and p = 0.007 for rises). **B)** Net effect of chirps on electric images specifically between sender and receiver, paired Wilcoxon signed-rank test: Type 1, p = 0.37; Type 2, p = 0.74; Type 3, p = 0.75; Rise, p = 0.15. Within-chirp distance-related effects: type 1, 2.7-4.0 cm: p = 7.3 × 10⁻⁵ (trials 34/39, 87%); type 1, 9.0-23.7cm: p = 0.012 (trials 18/26, 69%); type 2, 2.4-7.0 cm: p = 0.0006 (trials 151/243, 62%); type 2, 16.8-54.0 cm: p = 1.7 × 10⁻⁸ (trials 214/323, 66%). Data points show individual measurements grouped by adaptive bin size, i.e. changing depending on the amount of measurements available (median ± MAD) for 2 cm bin distances. All data is obtained from recorded chirps and beats.

Overall, chirps not only induce significant changes in the current flow across the fish skin, but these changes are also spatially organized in a manner that may facilitate discrimination between different spatial configurations of sender and receiver.

Nonetheless, for chirps to be useful to the sender in probing spatial information, they should enhance the sensory representation of the receiver at the level of primary sensory afferents in a spatially dependent manner. To evaluate this possibility, we exploited established models of p-type electroreceptor afferents (so-called P-units) to assess whether chirps emitted at different locations produce neuronal responses that are more easily distinguished from background activity. In brown ghosts, the large majority of electroreceptors belongs to this receptor type, it is tuned to self-generated fields and thus it is best suited to encode its amplitude modulations (or AM; Szabo, 1965). Responses of primary electrosensory afferents were modeled in response to natural chirps while accounting for their different positional parameters (e.g., St-Hilaire and Longtin, 2004; Barayeu et al., 2023, 2026).

Local amplitude modulations were used as the driving signals for the P-unit models. Since the population of P-units is heterogeneous (e.g., Hladnik and Grewe, 2023; Barayeu et al., 2026), we simulated 46 different model neurons at each of the 99 selected nodes on the equatorial line of the animal (see methods for details). Each recorded chirp was emitted in a particular *situation* (i.e. a particular sender-receiver spatial configuration, **Figure S10A**), leading to specific spatio-temporal AM patterns. Considering equally long segments of P-unit responses to beats, with or without chirps, we estimated the detectability of the foreign fish in each *situation* through a receiver operating characteristic (ROC) analysis (see methods).

Results showed that the receiver-fish detection based on the beat alone was lower than with chirps (determinants: 0.31 ± 0.26 vs. 0.60 ± 0.27, p < 0.001, Mann Whitney U-Test, N = 46). The majority of cells (N = 28, ∼60%), showed low detection performance during the beat, but gain through chirping (**Figure S10A**, **Table S1**). In contrast, out of 46 model cells, 18 (∼39%) showed medium or high detection performance based on the beat alone (assessed by simply comparing responses to beating and non-beating signals), and these cells showed only very limited or no gains in detection performance through chirping. Only a single cell (∼2%) showed a loss in the average detection performance due to chirp-induced changes in sensory input (**Table S2**).

In general, the improvement of beat detection varied across model neurons and, although detectability was positively correlated with the strength of the chirp response (**Figure S10D**), it is important to note that different chirp types (short and large) may engage complementary excitatory or inhibitory electrosensory pathways (Mehaffey et al., 2008) as a result of opposite effects on P-unit activity (i.e. synchronizing or desynchronizing, respectively; Benda et al., 2005). This means that potentially, chirps of either type, may be capable of improving beat detection even if they exert dampening effects on P-unit activity. However, since the ROC analysis did not depend on the direction of the chirp-induced change in P-unit firing, but on the statistical discriminability between responses with and without chirps, both increases and decreases in P-unit activity may have contributed to chirp detection.

In addition, a reduction of baseline P-unit firing - transiently induced by shifting the beat frequency into a lower-sensitivity range of the electroreceptor tuning-curve (Bastian, 1981) - although resulting in reduced theoretical detectability (Walz et al., 2014; Barayeu et al., 2023; **Figure S11**), may nevertheless result in enhanced activity in downstream circuits. Eventually, a stronger detection performance was observed across models, in cells with higher baseline firing (**Figure S10B-E**), indicating this parameter is the best predictor of P-unit performance.

As expected, the efficacy of receiver-fish detection during chirping varied strongly with distance and other geometrical parameters of sender-receiver interactions. Yet, even if chirps predominantly occurred at close range, in the majority of cases receiver-fish could not be reliably detected from the beat alone (detection performances below 0.5 in **Figure S12A**). In such situations, chirps substantially improved detection performance (compare low-detection performance ranges in **Figure S12A** and **S12B**). In general, the gain in detection was most prominent when beat-based detection was initially poor, an expected ceiling effect given that detection performance is bounded at a maximum value of 1.

Altogether, these results corroborate the idea that chirps may be used to compensate for reduced detectability - perhaps at specific body locations - of conspecific EODs detected under challenging electrosensory conditions (**Table S3**).

Sudden changes in reciprocal positioning or simply ambiguous, fragmented and partially occluded sensory inputs, often require sensory systems to adjust the gain of incoming inputs by reorienting sensory organs or by transiently altering their tuning in order to avoid input degradation (Zweifel and Hartmann, 2020).

Our findings indicate that chirping is potentially capable of serving an analogous function in electrosensation: rather than enhancing beat detection indiscriminately, chirps preferentially improved detection when the underlying beat provided insufficient information, particularly at high Δf regimes (**Figure 8**), which do represent a context in which P-unit gain is comparatively low (Benda et al., 2005). Conversely, the lower gain induced by small chirps at lower frequency beats could be considered an equally meaningful improvement if one considers repeated chirping, a condition indeed occurring more often at lower Δfs. Thus, chirps could improve beat detection (and consequently conspecific electrolocation) in an adaptive and frequency-dependent manner. These results are consistent with previous theoretical estimates of chirp-induced beat interference at positive and negative Δf values (Figure 9, Appendix 1, in Oboti et al., 2025). Overall, chirping may represent a context-dependent mechanism for compensating for otherwise degraded or sub-optimal electrosensory information, complementing the spatial dependence of chirp emission identified here.

**Figure 8.**
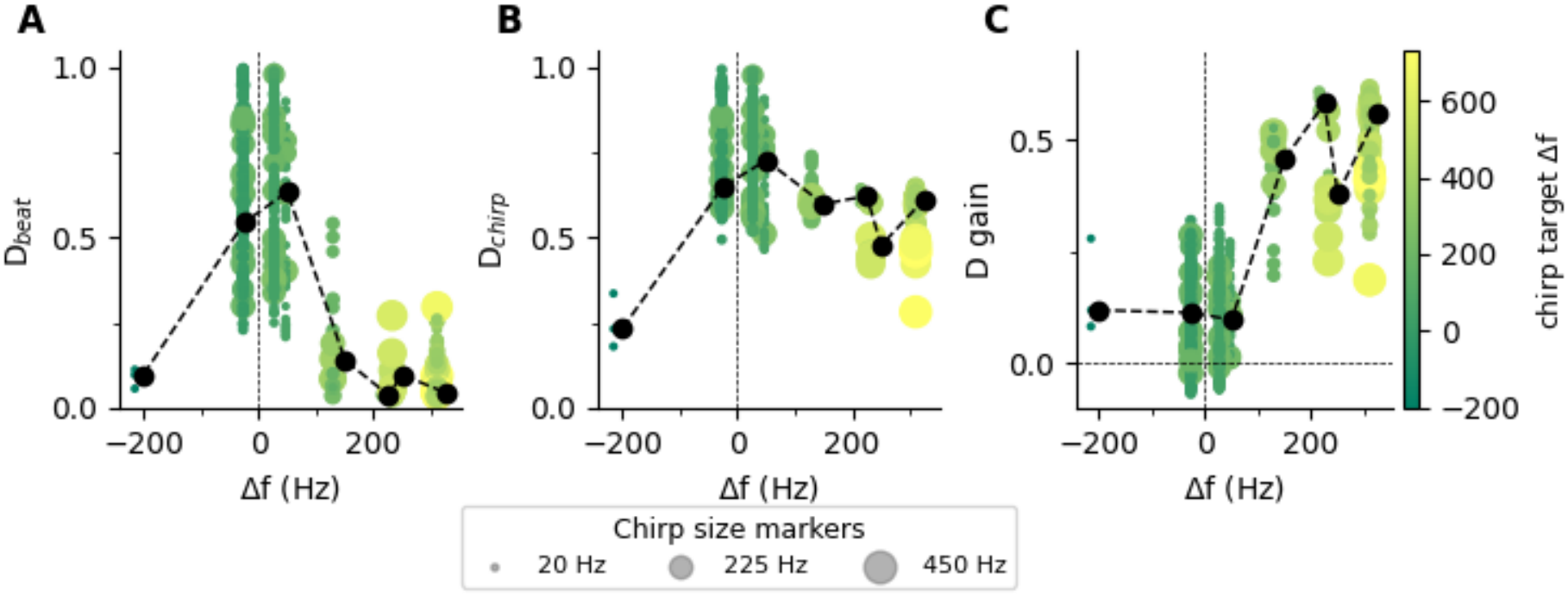
Detection gain by chirping depends on beat frequency and reciprocal positioning. **A)** Receiver-fish detection performance based on the beat response of P-units as a function of the beat frequency (Δf). Each dot is the average over all models and all body positions for a particular detected chirp recorded in an interaction between two brown ghosts. Black dots and the dashed line show the median performance. Marker size represents the chirp size and the color code shows the beat frequency that arises at the peak of the chirp. **B)** The same as A but detection is based on the chirp response. **C)** Detection gain through chirping.

## Discussion

This work builds directly on our recent behavioral analysis of chirping behavior in *Apteronotus leptorhynchus* (Oboti et al., 2025), extending it into the spatial domain. While our previous study focused on how chirp production correlates with locomotion, distance, and social context, the present experiments address the sensory consequences of these correlations, specifically, whether chirps are spatially biased and whether they can convey spatial information and therefore function as self-directed probing cues. By localizing chirps in freely interacting fish and quantifying relative positioning of sender and receiver, we showed that chirp emission is not randomly distributed in space, but occurs preferentially within short ranges and at specific angular configurations. Playback experiments confirmed the presence of angular bias for both egocentric and allocentric referencing. Using moving playback electrodes, we further showed that chirping specifically increases while swimming around obstacles, indicating that clutter-related effects on chirping (Oboti et al., 2025) are not the mere result of target occlusion, but correlate with active sensing.

Importantly, exposure to playback dipoles at different orientations of the dipole axis showed that fish were more tightly aligned with the dipole axis in trials with chirps than in trials without, adjusting position after orientation shifts to stay near the poles and avoid the equatorial line (i.e. fish tracked dipole orientation changes). Chirping increased immediately after these shifts and correlated with performance, as trials lacking this *orientation tracking* response were devoid of chirps.

By forcing turn-taking in a target reaching task in which fish try to approach playback mimics through a meandering maze, we further show that chirping bouts are localized more densely in correspondence with turn-taking locations, as opposed to regions in which fish are swimming along the tank walls. Perturbation of chirp detectability obtained by adding electrical noise to playback signals, resulted in altered chirp-type usage without noticeably impairing task performance. This further supports the view that chirping is an adaptive response to the electric environment rather than a consequence of the animal’s internal state.

Finally, by modelling the effect of chirps on the electric images calculated from real social interactions, we obtained further evidence supporting a probing function: 1) compared to plain beats, chirping induces more prominent changes in the current flow around the sender fish, as shown by electric image comparison, 2) these current flow changes make beats containing chirps better detectable by electroreceptors (P-units) than plain beats, 3) this effect appears to vary depending on beat frequency values (Δfs). Taken together, these findings support the idea that chirps can be used as self-referenced probing signals modulated by electrosensory context, as indicated by estimates of electric images and electroreceptor modeling.

Altogether, these results provide the first direct evidence that chirp emission is structured according to the spatial geometry of sender and receiver, supporting an active role in modulating electrosensory input during active sensing. The following arguments are made in further support of this idea.

### Spatial constraints on chirp production

One of the main results presented in this study is the demonstration that chirp emission increases during changes in perceived electric field geometry, including sudden changes imposed experimentally as well as fine-scale distortions encountered as the fish swim through cluttered spaces.

The consistent decline in chirp rate with increasing distance observed across experiments in this as well as in our previous study (Oboti et al., 2025), together with the angular bias observed between senders and receivers (either conspecifics or playback electrodes), demonstrates that chirping is preferentially associated with close-range interactions (as also suggested by, e.g., Zupanc et al., 2006; Hupé et al., 2008; Henninger et al., 2018). Such structured emission patterns are difficult to reconcile with a purely communicative function, especially in the face of evidence demonstrating that interactive social behaviors can be initiated at much larger distances (e.g., Henninger et al., 2018; Raab et al., 2021). Communication signals can, of course, be spatially directed (e.g., courtship displays; Hagedorn and Heiligenberg, 1985), but their emission should then depend on who the receiver is and how it responds. Chirping showed neither: chirp sequences of interacting fish were largely self-referenced, and directed behaviors such as chasing or attacking were seldom accompanied by chirps (Oboti et al., 2025). Instead, chirping patterns align well with the *probing hypothesis*, according to which these signals are used to actively modulate and refine the electrosensory input generated during close interactions (see correlations with *wrestling* in Oboti et al., 2025).

The occurrence of higher chirp densities within localized symmetrical domains of the receptive field links chirping to body regions where receptor density is highest, but where, for conspecific signals, passive spatial resolution remains limited (Ramachandra et al., 2026). Chirping may thus enhance localization, rather than mere detection, of nearby beat-generating sources (i.e. conspecifics or other sine-wave weakly electric fish within comparable frequency ranges). In addition, the emission of chirps in response to non-naturalistic (yet beat-generating) signals shown here and in our previous study (Oboti et al., 2025), should also not be overlooked. Communication signals are typically thought to be the results of fine evolutionary adaptations between senders and receivers, in relation to the semantic content of the information relayed between the two. However, while we have not seen so far any sign of this information transfer, we saw instead an adjustment of chirping to the geometry of the target EOD generating dipole. Both observations support the *probing hypothesis* (Oboti et al., 2025).

An alternative explanation, in favor of socially relevant semantic contents of chirps, could be that chirps emitted at specific locations may have some ritualistic value. This might be concluded from behavioral observations in courtship and mating contexts, which do imply quite standardized body postures (e.g., Hagedorn and Heiligenberg, 1985; Henninger et al., 2018). Nonetheless, these very same observations are compatible with the opposite argument, as the use of chirps in specific relative body postures also aligns with a self-referential function.

The dependence of chirp distribution on dipole orientation - consistently observed throughout this study - suggests that chirping is spatially contingent on the configuration of the external electric field relative to the fish’s body. This raises the possibility that chirp emission is associated with spatially selective electrosensory sampling, although the reported experiments do not establish whether such modulation reflects preferential use of particular body regions or differences in their sensory resolution.

Eventually, the probing perspective could also help to explain the apparent contradiction between the high chirp rates observed in agonistic encounters (more frequent among males) and the lack of consistent differences - in terms of chirp types - between male and female responses to playback stimuli reported in our previous work: aggressive interactions (more frequent in males) do imply more pressing needs for probing and reciprocal exploration, while responses to static playback EOD mimics probably do not. In agreement with this, and as previously reported, even low chirpers, such as female brown ghosts, dramatically increase chirp emission during escape attempts (Oboti et al., 2025).

### Dynamic field interactions and the role of environmental complexity

Brown ghosts, like other electric fish, use electrosensory information to navigate space and sense their surroundings. This capability has been extensively studied in electric fish lineages, including Gymnotiformes (e.g., Shieh et al, 1996), mormyrids (Pusch et al., 2008), Siluriformes (Baranyuk, 1981) and elasmobranchs (Kalmijn, 1971), and from this research it became clear that electroreceptors evolved independently in different taxa to achieve, in different environments, the same primary functions: from orienting through weak electrical gradients, on a large scale, to detecting food items or sensing finer environmental textures, based on their electrical differences (see Crampton, 2019, for an in-depth review).

Yet, due to the very nature of underwater electric fields (highly dynamic, unstable and subjected to heavy degradation with distance), sensing the environment through electrosensory inputs is a challenging task, regardless of how well an electrosensory system is adapted to its environment. Active efforts are in fact required, to constantly adjust the sensory flow and increase the gain of information processing. This can be achieved by either adapting the position and orientation of receptor organs or by adjustment of the probing signals: adaptive adjustments of body posture can expose those electroreceptor arrays capable of better resolving stimulus source (e.g., Pedraja et al., 2016; Pusch et al., 2008), while the rate of probe emission can be tuned to movement speed and target proximity (e.g., Moeller et al., 1989; Arnegard and Carlson, 2005). Chirping may represent a mechanism to actively alter electrosensory input without significantly altering body position (movement may give away the fish location to eavesdropping predators; Catania, 2015). Similar to other probing behaviors observed in mormyrids emitting pulse-type EODs (Toerring and Moeller, 1984; Hofmann et al., 2014), chirps are, in fact, preferentially produced when brown ghosts are rather stationary and close to their targets (**Figures 1**, **3**, **5**, **6B**), suggesting an active attempt to maintain constant, if not to minimize, all the other obvious sources of electric field perturbation associated to locomotion.

This does not mean that spatial and topographic information extracted from electrosensory input should be expected to be only static. In fact, the neural substrate underlying primary electrosensory processing is well suited to extract the complex spatio-temporal features of electric fields even during locomotion (Shumway, 1989; Khosravi-Hashemi and Chacron, 2014). Furthermore, the primary afferents of electroreceptors are organized into parallel pathways that convey convergent, topographically organized input to the electrosensory maps of the *electrosensory lateral line lobe* (or ELL; Krahe and Maler, 2014), providing an organized neural substrate for the extraction of spatial information. Electrophysiological studies have indeed shown that these maps provide the raw basis for sensory representations upon which higher-order circuits build to support more complex spatial behaviours (Heiligenberg, 1988; Jun et al., 2016; Engelmann et al., 2021; Wallach et al., 2022).

In the light of these considerations, the fact that all topographic maps in the ELL potentially respond to chirps (e.g., Krahe and Maler, 2014), makes all EOD frequency modulations spatially structured signals. This does not necessarily imply a spatial meaning, but it means that the neural architecture for chirps to have one is certainly present.

Along these lines, chirps may provide a way to repeatedly modify sensory input to prevent, or limit, habituation to a given electrosensory scene and refresh its higher-order representations. By inducing abrupt, stereotyped and spatially structured changes in electroreceptor firing (e.g., Babineau et al., 2006; Kelly et al., 2008; Walz et al., 2013), chirps could enhance successive snapshots of the same scene (on the whole fish body), facilitating the extraction and comparison of spatial information across time. Such a mechanism could, in principle, contribute to spatial processing at multiple levels: from a more effective processing of spatial information within the ELL-based electrosensory maps, to the improvement of more complex cognitive tasks based on this type of sensory input, such as scene recognition and episodic spatial memory (similar to what has been shown in the visual system; Michler et al., 2009; Rolls et al., 2025).

Alternatively, in unstable sensory contexts, such as complex freshwater habitats, where turbidity and physical obstructions can constrain sensory information from other sensory modalities (Crampton, 2019), chirping may represent an adaptive sensory strategy to standardize electrosensory input and thus preserve electric image continuity (or simply EI contrast) when the perceived electric field geometry changes in rapid and unpredictable ways. Along these lines, it would be interesting to test whether the lowering chirp rates, often observed over repeated playback trials, is due to learning of the spatial layout of the recording settings (through the integration of self-referenced sensory cues acquired through locomotion with fixed and more stationary landmarks) or whether instead it is caused by a broader “behavioral habituation” to the experimental manipulation. An idea often taken for granted, but never truly explained, is: what are brown ghosts habituating to? And why are they? They are certainly not becoming less aggressive or less interested in mating, rather the opposite. In summary, a transient change in the beat pattern (induced by chirping) could either help recover electrosensory contrast or add predictable stereotypies, which may be useful in presence of dynamic electric field distortions. Both features would position chirping within a broader class of active-sensing behaviors (homeoactive) and motor actions (alloactive) that briefly restructure sensory input to optimize perception (Zweifel and Hartmann, 2020).

In this and our previous work, we have provided behavioral evidence aligned with this interpretation: 1) during target-reaching and orientation-tracking tasks, we have shown that chirps consistently occur at locations associated with behavioral adjustments, such as turns or tank corners, whereas they were less prominent during straight swimming bouts; 2) in experiments in which dipole fields were orthogonally alternated, trials in which fish did not track these orientation changes contained fewer chirps; 3) chirp habituation of fish pairs interacting through a mesh divider (i.e. decreased chirping levels after extended cohabitation) almost returned to control levels simply as a result of moving around tank objects such as plants, shelters and rocks (Oboti et al., 2025, unpublished data). Altogether, this evidence delineates a framework within which chirps can realistically contribute to sensory acquisition and spatial control of electric images, a feature typical of sensory probes used during active sensing (Wohlgemuth et al., 2016; Odegaard et al., 2015; Pluta et al., 2017).

### It may all be about contrast

Modeling of electric images based on real social interactions provides a quantitative basis for the hypothesized probing role of chirps. Compared to plain beats, those containing chirps produce measurable changes in current flow around the sender, which increase the detectability of field gradients sensed by electroreceptors. These effects are frequency-dependent and variable across chirp types. Benda and coauthors previously demonstrated a synchronizing effect of small chirps and an improved chirp-over-beat response in P-units (Benda et al, 2005). This effect seems to reverse for larger chirps, which typically disrupt the highly synchronous firing of P-units at higher frequency beats temporarily suppressing downstream inputs (Benda et al., 2005; Walz et al., 2014; Metzen et al., 2016). In both cases, recordings of chirp responses in the ELL indicate that, indeed, either type of chirp-mediated input can shape pyramidal neuron firing rates as a function of chirp FM, engaging pathways responding to either excitatory inputs (ON-cells) or those responding to input suppression (OFF-cells, Marsat and Maler, 2010).

Interestingly, conspecific location appears to be encoded more accurately by ON-type and deep-layer pyramidal cells than by OFF-type and superficial ones (Milam and Marsat, 2026). Chirps that transiently increase P-unit firing, such as small chirps, may therefore preferentially feed the spatially more accurate stream, a prediction that could be tested by recording ELL responses to chirps emitted at the geometries identified here.

The FM dependency of chirp-enhanced electrosensory gain could also be explained in terms of electroreceptor tuning: moving P-unit firing away from optimal responses might engage OFF-lines in the ELL, acting in parallel with the spatially more accurate ON-lines. This means that parallel ON-OFF lines within the peripheral electrosensory pathways are not necessarily specialized in processing different chirp types , but rather in resolving EOD frequency modulations in a more granular way, depending on both chirp FM and the baseline EOD frequency difference.

A similar ON-OFF circuit architecture is responsible for enhancing visual contrast in the retina, where ON and OFF pathways encode light increments and decrements, emphasizing changes in input over more static signals (Freed, 2000; Wässle, 2004). A comparable principle also operates in the auditory system, where parallel excitatory and inhibitory circuits in the midbrain contribute to the detection and sharpening of temporal and spectral changes in ongoing sounds (Ono and Ito, 2018). The torus semicircularis (TS), the electrosensory midbrain, homolog of the mammalian inferior colliculus, similarly receives parallel ON- and OFF-type inputs from the ELL and integrates them into more selective electrosensory representations (Aumentado-Armstrong et al., 2015; Metzen and Chacron, 2019). From this perspective, the synchronizing and desynchronizing effects of chirps could represent complementary strategies for enhancing sensory contrast, generating detectable discontinuities in otherwise monotonous beat patterns.

In summary, although we still lack a systematic and high-throughput assessment of chirp-mediated sensory gain for all chirp types, in light of the evidence provided here, we posit that chirping is capable of enhancing the earliest stages of beat processing in at least two ways: 1) increasing electrosensory gain and 2) modulating synchronous activity in peripheral afferents. Both mechanisms have detectable effects on upstream pyramidal neuron firing in the ELL.

Yet, there is another potential role for chirps in shaping beat processing that may contribute constructively to sensory encoding and deserves further investigation. In addition to the possible signal/noise “enhancing” effect, chirps may act by transiently shifting P-unit firing towards frequency ranges to which they are more sensitive (Bastian, 1981; Walz et al., 2013; Barayeu et al., 2026). Evidence of this can be obtained by normalizing chirp FM on Δf and EODf, and noting how the beat frequency recorded during a chirp falls within (or far away from) the optimal ranges for electroreceptor firing (based on frequency folding, Barayeu et al., 2023, 2026; **Figure S11**).

Furthermore, by transiently and simultaneously altering beat generated EIs symmetrically relative to the body axes (rostral-caudal, left-right, dorsal-ventral; **Figure S9**), chirps can potentially support the detection of finer spatial details in the geometry of an interfering EOD (generated by a nearby conspecific) and thus conspecific electrolocation.

Last, chirps could “recenter” or “adjust” the EI contrast at the level of the electrosensory fovea (i.e. the fish head) based on what the fish wants to “focus on” in a given moment, by transiently altering the sender EOD phase. While it is true that over the course of a second the *fovea* of the electrosensory systems gets exposed to all possible beat values (hence we would not need a probe at all) - in particular body configurations beat contrast could be lower than usual due to specific phase effects in specific body positions (e.g., Fotowat et al., 2013; Yu et al., 2019). This effect could make chirps comparable to other probing behaviors such as saccades, sniffing and whisking.

## Conclusions

Our results demonstrate that chirps in *Apteronotus leptorhynchus* are not merely social emissions but structured, spatially modulated events, consistent with active control of electrosensory input. In light of the numerous reports linking chirping to social communication, proposing that frequency modulations of sinewave electric fields could represent a form of active sensing is not a way to deny the existence of electric communication in this species, but only an invitation to look at its functional significance more critically. After all, chirping may even enable other forms of electric interactions so far left completely unexplored. Perhaps one could find suggestions in Mary Hagedorn’s earlier work, at the beginning of this long journey: the reciprocal “electric touch”, detectable whenever two brown ghosts are in close proximity, could be enhanced, or even nuanced, by the presence of chirping (Hagedorn and Heiligenberg, 1985). This perspective establishes the bases for future mechanistic studies on both sensory acquisition and social communication.

## Materials and Methods

### Animals

A total of 105 *Apteronotus leptorhynchus* of both sexes - age ranging between 2-3 years - were obtained from tropical fish importers and housed in individual 80 x 35 x 40 cm aquariums under a 12/12 light cycle. Fish were allocated to the different experiments as indicated in the table below. In all groups both sexes were equally represented, when possible. Throughout the experiments, the water was continuously filtered, water conductivity was maintained between 200-300 µS cm-1, temperature between 23-26 °C and pH between 6-8. The home-tank environment consisted of PVC shelter tubes and plastic plants. The fish were fed 3 times a week with red mosquito larvae. Prior to each experiment, the fish’s EOD frequency (EODf) was measured. This parameter was used to estimate their sex after normalizing it to a water temperature of 25.0 °C using a Q10 of 1.6 (Dunlap and Ragazzi, 2015; Dunlap et al., 2000). Although a more accurate way to determine the sex of brown ghosts would be to consider other morphological features such as the shape of the snout (Hagedorn and Heiligenberg, 1985), the body size, the occurrence of developing eggs, these features are strongly age-dependent, and EOD frequency has been extensively used for this purpose (e.g., Meyer et al.,1987; Bastian et al., 2001).

EOD recordings were performed as previously described (Oboti et al., 2025). Analysis and categorization of chirps were carried out following previously described methods (see Oboti et al., 2025).

**Table 1.** Summary of fish used and chirps counted for all experiments: number of subjects used and chirp counts (totals and partial counts related to different chirp types). In the EI calculations shown in Figure 7, chirps with incomplete parameters were excluded (N= 277).

| **Experiment** | **N fish** | **N chirps** | **type 1** | **type 2** | **type 3** | **rises** |
|---|---|---|---|---|---|---|
| chirp map (figure 1) | 22 | 1409 | 230 | 1043 | 77 | 59 |
| passive distance (figure 3) | 11 | 5969 | 1927 | 3128 | 394 | 520 |
| active distance (figure 3) | 10 | 1765 | 626 | 813 | 274 | 52 |
| dipole rotation (figure 4) | 8 | 1572 | 285 | 1091 | 148 | 48 |
| crossed playback (figure 5) | 9 | 1303 | 517 | 593 | 78 | 115 |
| motion + clutter (figure 6) | 22 | 3131 | 901 | 1403 | 724 | 103 |
| maze test - I (figure S7) | 12 | 496 | 97 | 347 | 10 | 42 |
| maze test - II (figure S7) | 12 | 640 | 374 | 197 | 48 | 21 |
| **totals** | **106** | 16285 | 4957 | 8615 | 1753 | 960 |

### Recordings of fish pairs

#### Experimental setup

Fish pairs were placed in 80 x 35 cm tanks and recorded for 15 minutes during interactions across a mesh divider. Prior to the introduction of the fish, the tank was heated to 23.2-25.9 °C using heating rods. Water conductivity ranged between 240-276 μS cm-1. A perforated plastic divider was placed in the middle of the tank to avoid fighting and to facilitate assessing the fish’s relative positions and discriminating between the two. Similar dividers were also placed around the edges of the tank, shielding the recording electrodes from the fish. This resulted in two identical aquarium compartments, each of which was equipped with a shelter tube (diameter = 4.5 cm; length = 17.0 cm) made from transparent plastic to offer fish the opportunity to hide. Both fish were introduced to the tank without previous habituation. EOD and video recordings were performed in the same way as described below for the playback experiments. Recordings took place in complete darkness and were carried out using infrared video cameras (wavelength 850-920 nm).

#### Chirp timestamp detection

Chirp timestamps were manually annotated using a custom-made MATLAB script scrolling through fast-Fourier transformations of voltage recordings of the EOD sampled at 20 kHz, and using an FFT window size of 2^12, with 90% overlap. A moving frame of 20 seconds was used to facilitate chirp visualization. In our experience, this method provided the most reliable way to detect all chirp types, even compared to automated MATLAB-based heuristics or machine learning methods. On average, a 30-s long recording took an experienced observer 60 s to be analyzed. See our previously published methods for further details (Oboti et al., 2025).

#### Chirp-triggered spatial parameters during paired recordings

The reference fish (*fish1*) was rotated using a 200 pixel segment with a head reference (first body segment was rotated to be aligned with the pivoting point on the head). The interacting conspecific (*fish2*) angles were calculated using the *fish2* head and the *fish1* head plus first body segment (egocentric), or using the *fish2* tail as pivoting point, the head of *fish2* and the azimuth above the *fish2* tail (allocentric). Heading direction was calculated measuring the angle defined by the two fish longitudinal axes. The quadrant was determined by calculating the relative positioning of the median point calculated from the 200 coordinates of the two fish body lines. The facing direction was determined based on the quadrant, establishing the relative position of the head and tail of *fish2*. Body circularity indexes were determined in the following way: if a fish was horizontal, the ratio of ΔY/ΔX was used; the inverse ratio was used for vertically oriented fish (refer to Figure S1C).

#### Sender-receiver orientation classification

Fish body positions were extracted as ordered coordinates from head to tail. The heading of each fish was defined as the vector from tail to head. Relative body orientation between pairs of fish was calculated as the signed angle between the heading vectors of *fish1* and *fish2*, using the two-dimensional cross and dot products. Orientation categories were assigned based on this angle: parallel (0° ±30°), antiparallel (180° ±30°), perpendicular left (+90° ±30°), and perpendicular right (−90° ±30°). Independently, the facing direction of *fish2* towards *fish1* was determined by comparing the minimal Euclidean distances from *fish2*’s head and tail to all points along *fish1*’s body. *Fish2* was considered facing towards *fish1* if the head was closer than the tail, and facing away otherwise. For quality control, a diagnostic figure was generated for each pair, showing body trajectories, head markers, and orientation vectors (refer to Figure 1F).

#### Chirp density maps

Chirp-triggered video frames from fish pairs interacting across a tank divider were processed to automatically extract body axes, using a custom-written MATLAB script. Receiver orientation values were calculated based on the body axes of sender and receiver fish.The spatial domain was divided into a two-dimensional grid of 40 × 40 bins. For each bin, chirp density was computed as the number of observations falling within that spatial region. Orientation values were summarized using the median in order to provide a more robust estimate. Bins containing fewer than three observations were excluded to reduce noise-driven artifacts. To improve spatial continuity while preserving local structure, maps were smoothed using a Gaussian filter with a standard deviation of 0.7 bins. Smoothing was normalized by the local occupancy mask so that interpolation occurred only within supported regions of the dataset. Poorly sampled regions were removed from the orientation map and rendered transparent, preventing artificial extrapolation into empty areas.

### Playback experiments

#### Recording setup

**Table 2.** List of devices used for the playback experiments.

| **Device** | **Model** | **Manufacturer** |
|---|---|---|
| Amplifiers (5x) | DPA-2FSL and DPA-2FS | npi electronic GmbH |
| Camera | Grasshopper3 GS3-U3-41C6NIR | Point Grey Research Inc. |
| Computer | OptiPlex 7080 | Dell Technologies Inc. |
| Data acquisition system | ni USB-6211/PCIe 6321 | National Instruments |
| Stimulus Isolator | ISO-STIM-01M | npi electronic GmbH |
| Playback electrodes | graphite rods (6mm x 50)x2 |  |
| Heating rods | 3614 Aquarium Heater | EHEIM GmbH & Co. KG |
| Infrared illuminators | Monitoring infrared light 940 | CMVision |

##### Signal calibration and features

In all playback experiments, the amplitude of EOD mimics was set to the mean electric field amplitude of adult brown ghosts measured perpendicular to the body surface at the level of the operculum (1 mV/cm). Measurements were made using chlorinated silver-coated calibration electrodes placed 1 cm apart at the nearest position that could be occupied by the fish during the experiment (e.g., near the mesh barrier, beyond which the playback dipoles were positioned). For experiments using rotating playback electrodes, calibration was performed with the electrodes positioned at the mesh tube where the fish was placed during recordings. In the alternating-dipole experiment, calibration electrodes were positioned at the center of the circular arena. The same calibration procedure was used for the remaining playback experiments unless otherwise specified.

EOD mimics consisted of pure sine-wave signals without harmonic components, which are sufficient to elicit robust responses in P-type electroreceptor afferents and capture the principal electrosensory features relevant to beat and chirp encoding (Bastian, 1981; Benda et al., 2005). Unless otherwise specified, playback duration was 60 s, with 2 s amplitude ramps at signal onset and offset to avoid abrupt transitions. In some experiments only positive Δf values were used. This choice was due mainly to the need to maintain the duration of each behavioral manipulation as short as possible, while different conditions were tested. Nonetheless, despite the fact that positive and negative differences in beat frequency can be perceived by the fish, we did not observe any tendency to behave differently in response to either stimulus category, in agreement with previous research.

##### Assessment of chirping in circular enclosure (passive distancing)

Experiments were conducted in a 2 m x 1 m aquarium in which a circular plastic enclosure (50 cm diameter) was used as a confinement area for the subject fish. A 25-30 cm wide window was opened on one side of the enclosure and covered by a fine plastic mesh, to allow electrical interaction with the tank environment.

Signals were emitted via a pair of electrodes, placed outside the opening at increasing distances: 0, 20, 40, 60, 80, 110, 140 cm. Playback electrodes were suspended by a holder mounted on the tank sides such that the playback source was located at circa 5 cm above the bottom of the tank. Playback signals were generated through MATLAB and sent to two stimulus isolator modules (ISO-STIM-01M, npi electronic GmbH; Germany). A playback session consisted of 8 playback trials, each characterized by a different Δf (i.e. delta-F or DF) value: ±200, ±100, ±50, ±5 Hz. Each Δf session was carried out independently from the others, in a random order. Within a session, each trial was one minute long (50 s playback + 5 s pauses before and after, this was useful to better define stimulation windows and to calculate the frequency of EOD stimuli based on the fish own EOD detected during the first few seconds) with 2 min inter-trial interval. Trial order was randomized. Prior to each recording session, fish were habituated for 25 min to the recording environment.

##### Assessment of chirping during active exploration (active distancing)

Signals were emitted via a pair of electrodes, placed at opposite sides of a 160 x 50 cm acrylic enclosure, within a 2 x 1 m aquarium. Playback electrodes were placed on perforated plastic holders to be located at circa 5 cm above the bottom of the tank next to the short sides of the enclosure. Playback signals were generated through MATLAB and sent to two *stimulus isolator* modules (ISO-STIM-01M, npi electronic GmbH; Germany) in an alternating fashion. A playback session consisted of 10 playback trials for each of three Δf values chosen: +5, +20, +100 Hz. Each Δf session was carried out independently from the other two, in a random order. Within a session, each trial was one minute long (50 s playback + 5 s pauses before and after) with 2 min inter-trial interval. Prior to each recording session, fish were habituated for 25 min to the recording environment.

##### Assesment of EOD source motion on chirping

Signals were emitted via a pair of electrodes secured on a plastic rod screwed on a linear actuator moving above the tank and anchored to an aluminium rack. The rack had rubber feet and the tank was positioned on a heavy duty aluminium frame with vibration isolating pads under its feet. Both structures were standing on a linoleum floor. These features isolated the tank environment from vibrations originating from external sources. The linear actuator consisted of an arduino board (Arduino Uno) connected to a stepper motor. Movement velocities of the playback electrodes were 4.2 cm/s, 6.4 cm/s, 9.1 cm/s. The playback electrodes were moving at circa 5 cm from the bottom of the tank.

##### Effect of clutter accessibility on chirping

In the playback experiments assessing the effect of clutter (i.e. submerged plastic plants), playback signals were emitted on alternating sides of a 50 x 160 cm enclosure within a large 100 x 200 cm aquarium. Rectangular windows were cut in the short sides of this PVC enclosure and covered with a plastic mesh, to ensure good electric access to the playback electrodes, located on the other side of these barriers. The playback signal lasted for 60 s, it was followed by a 2 min inter-trial interval devoid of any stimulus and it was repeated 8 times (total trial duration = 24 min). We ran a total of 8 trials and for each used a specific EOD frequency set as a Δf relative to the fish’s own EODf: the Δf values used were ±200, ±100, ±50 and ±5 Hz.

##### Assessment of chirping as a function of egocentric and allocentric angles

Experiments were conducted in a 2 x 1 m aquarium in which a mesh tube (25-30 cm long with a 4 cm diameter) was used to constrain fish movement. The tube was closed with a silicon lid on one end. The other end was closed with a cap made of the same mesh plastic material the tube was made of. This solution had the desired consequence to keep the fish position unchanged during all trials: with rare exceptions (which were excluded from the analysis), all fish maintained a constant orientation within the tube, with the head pointing to the mesh area and the tail to the silicon lid. This change in head-tail orientation was detected from symmetrical changes in EOD waveform.

Playback stimuli were emitted via an electric dipole suspended from above by an L-shaped holder made of aluminium and plastic (the plastic part held the electrodes under water) and anchored to an external rack (see above). The playback electrodes were lowered and placed at circa 5 cm from the bottom of the tank. A rotating motion with a ∼30 cm radius (*r*) was applied to the aluminium arm by an Arduino-controlled stepper motor moving at circa 5 cm/s around the fish. The axis of the rotation coincided with the center of the mesh tube containing the fish. *Egocentric* rotations referred to the center of the tube, whereas the center of *allocentric* ones was localized next to the fish at a distance equal to *r*. Playback signals were generated through MATLAB and sent to a stimulus isolator module (ISO-STIM-01M, npi electronic GmbH; Germany). A playback session consisted of 10 playback trials for each of three Δf values chosen: +5, +20, +100 Hz. Each Δf session was carried out independently from the other two, in a random order. Within a session, each trial was one minute long (50 s playback + 5 s pauses before and after) with 2 minutes inter-trial interval. Prior to each recording session, fish were habituated for 25 min to the recording environment.

##### Crossed-playback experiment

Experiments were conducted in a 2 x 1 m aquarium in which a circular plastic enclosure (50 cm diameter) was used as a confinement area for the subject fish. Four 2 mm plastic spacers were used to raise the enclosure above the tank bottom, to allow electrical interaction with the tank environment.

Playback stimuli were emitted via two electrode pairs, placed outside the enclosure, along its major axes and orthogonal to each other. Different from other experiments, the graphite electrodes were vertically oriented and were touching the bottom of the aquarium. The electrode orientation, the length of the dipole axis and the access to it did not attempt to mimic a naturally occurring situation. Playback signals were generated through MATLAB and sent to two stimulus isolator modules (ISO-STIM-01M, npi electronic GmbH; Germany) in an alternating fashion without pauses. A playback session consisted of 10 playback trials for each of three Δf values chosen: +5, +20, +100 Hz. Each session was carried out independently from the other two, in a random order. Within a session, each trial was one minute long (60 s playback) and playback signals were produced by either dipole in an alternating fashion. Prior to each recording session, fish were habituated for 25 min to the recording environment.

##### Maze experiment

Signals were emitted via a pair of electrodes, placed at opposite sides of a 160 x 50 cm acrylic enclosure, within a 2 x 1 m aquarium. Playback electrodes were placed at opposite ends of the enclosure on perforated plastic holders to be located at circa 5 cm above the bottom of the tank. Playback signals were generated through MATLAB and sent to two separate stimulus isolator modules (ISO-STIM-01M, npi electronic GmbH; Germany) in an alternating fashion. A playback session consisted of 10 playback trials for each of three Δf values chosen: +5, +20, +100 Hz. Each Δf session was carried out independently from the other two, in a random order. Within a session, each trial was one minute long (50 s playback + 5 s pauses before and after) with 2 minutes inter-trial interval. Prior to each recording session, fish were habituated for 25 min to the recording environment.

In each recording, one side of the enclosure was kept free from any obstacle, while on the other side (chosen randomly) the path to the playback source was blocked by three barriers, arranged orthogonally to the long side of the enclosure and made of perforated plastic. Each barrier was 35 cm long and was placed in contact with the opposite side of the following one, in order to create a meandering path to reach the playback electrodes (see Figure S7).

#### BEM and electric images

The results shown in Figure 7 were calculated using the boundary element method (BEM; Pedraja et al., 2014). This model has two main components: a geometric reconstruction of the fish’s body and a calculation of the transcutaneous field by solving the Poisson equation for the fish boundary.

Briefly, the BEM method determines the boundary electrical distributions by solving a linear system of M x N equations, where M represents poles and N represents nodes. The unknown variables in this system are the trans-epithelial current density and potential at each node. These variables are computed for each node and linearly interpolated for the triangles defined by the nodes, which form the geometry of the fish and objects. Fish geometry as well as internal and skin conductivities were modeled using realistic information.

Furthermore, the BEM method allows for the concatenation of multiple instants, enabling the rendering of an entire sequence of electric fields and resulting electric images incorporating realistic electric organ discharge (EOD) characteristics such as waveform, duration, and frequencies (see Pedraja et al., 2014).

Here, electric images were computed for each fish position and chirp scenario by simulating various phases (the simulations started with four equally spaced phase relationships between the sender and receiver EODs, and were then averaged) and were calculated as the sum of the changes in current flow induced at the peaks of the amplitude-modulated EODs throughout the entire duration of the chirp (analysis window = 500 msec), maintaining consistent timing for both chirp and non-chirp conditions, across approximately 800 body nodes. The ΔEI panel of Figure 7A (chirps vs. beat) thus shows the cumulative change in current flow over the entire body surface during a chirp compared to the same time window without a chirp.

Chirps utilized in the analysis were obtained from recordings of real fish pairs engaged in freely moving interactions (N = 11 fish pairs), with both fish producing chirps. The dataset consisted of 1409 chirps, categorized into 230 type 1, 1043 type 2, 77 type 3, and 59 rises.

### P-unit simulations

Based on the electric images calculated above, for each of the chirps that happened in the different behavioral situations, we selected 99 nodes on the equatorial line of the fish. For these nodes, the local amplitude modulations of the electric field were estimated and then used to drive 46 P-unit models (https://github.com/bendalab/punitmodel). The original set of model parameters consists of 72 parameter sets individually fitted to previously recorded data. As these model parameters include the respective EOD frequencies of the recorded animals, some of the model cells did not perform well when simulated EODs were matched to the behavioral observations used here and were discarded based on inspection of their baseline response properties (firing rate, coefficient of variation in the interspike-intervals, and the spike-time locking to the EOD). The final dataset contains simulation results obtained using 46 different model cells.

The P-unit model is a leaky integrate-and-fire (LIF)-based model that resembles the peripheral electrosensory processing (for details on the model see Barayeu et al., 2023). In brief: the electric field (consisting of the self- and foreign-generated electric fields, y(t)) is sensed by primary electroreceptors that synapse onto the dendrites of the P-type electrosensory afferents. These steps are modeled as a rectification (the synapse):

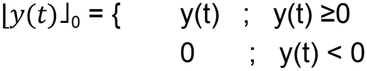

where y(t) is the combination of the self- and foreign generated electric fields. The rectified signal is followed by a low-pass filter (the dendritic conduction):

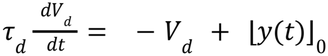

with τ*_d_* being the dendritic time-constant and V_d_ the dendritic membrane voltage. The resulting signal is then used to drive the LIF:

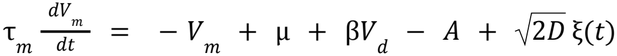

Where τ*_m_* is the membrane time-constant, µ is a constant offset current, β is a constant scaling factor, A is an inhibitory adaptation current, and 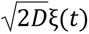 is an additive Gaussian white noise with the noise strength D. The adaptation current follows:

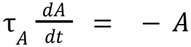

that is, it exponentially declines with an adaptation time-constant τ*_A_* (Benda and Herz, 2003). Whenever the membrane voltage (V_m_) exceeds a threshold θ = 1, an action potential is noted, the membrane voltage is reset to zero and the adaptation current is incremented by 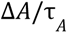. The P-unit model is integrated using the forward Euler method with a time step of 0.05 ms. The model is initialized with random start values for V_m_, A and the noise. Each simulation starts with a 2 s period of random input to ensure that the model is in random conditions for each simulation. The model responses to this pre-stimulus are discarded.

#### Model stimulation

The neuronal responses are predicted by driving the neuron model with only the self-generated EOD for 30 s to get the baseline response. The responses to chirps are estimated by embedding chirps of the behaviorally observed size and duration into the self-generated electric field. The chirp frequency excursion follows a Gaussian profile. The EOD amplitude dip amounts to 5% and also follows a Gaussian profile (Benda et al., 2005, Walz et al., 2014). Chirps occur once per second, for a total duration of 10 s.

To simulate an actual fish interaction, the foreign fish’s EOD frequency is chosen according to the behavioral situation and the foreign fish’s EOD amplitude is adjusted to induce AMs as observed in the electric image simulations above. The model is then stimulated with the sum of both signals. Each simulation is repeated 25 times.

#### Detection analysis

Foreign fish detection is assessed by means of the receiver-operating-characteristic (ROC) based on different sections of the simulated responses (Figure S10). From each set of responses, snippets of a duration of twice the chirp duration were cut from the baseline response (a), from the interaction response centered on the chirp (b), and from the beat response in the interchirp interval (same phase as the chirp, c). Two comparisons were made: 1) chirp response vs. baseline response and 2) beat response vs. baseline response. For each, the ROC analysis was performed on the distributions of (i) the distances within the baseline group (each baseline snippet compared to all other baseline snippets) and (ii) the distance between each comparison snippet (b, or c) and the baseline snippets. Distances between two responses p and q were calculated as the Euclidean distance with n being the length of the response snippets.

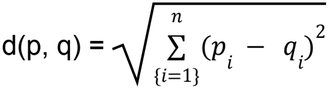

The central assumption was that the foreign fish is detectable, if the distance between a and b (or a and c) is larger than the within-baseline distances. From the ROC analysis we extract the detection performance as the area-under-the-curve and convert it to the determinant, which ranges between 0, not detectable, and 1, perfectly detectable.

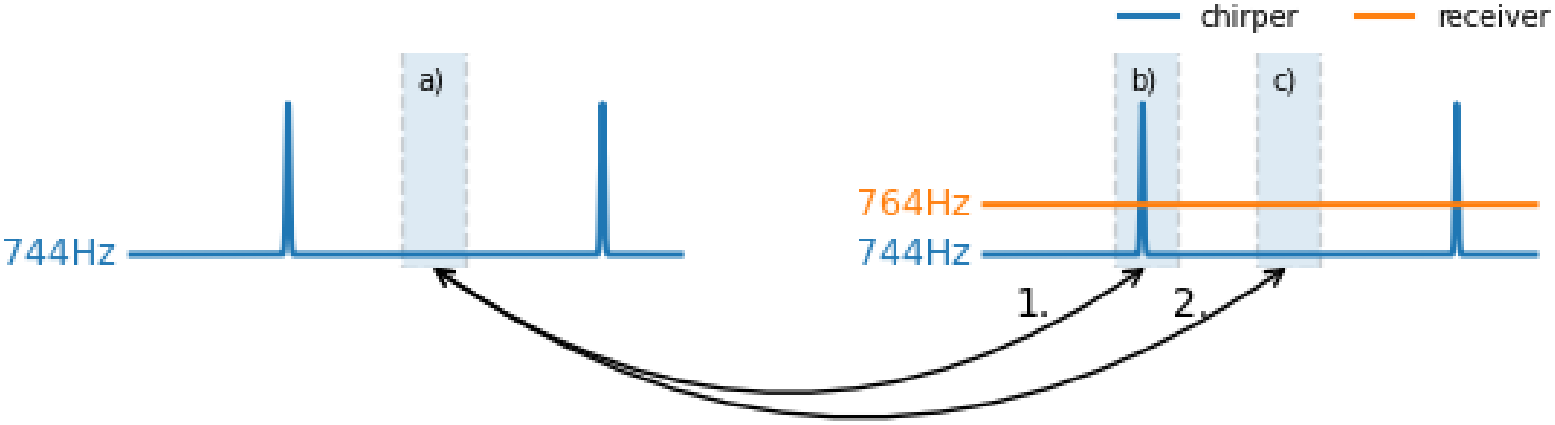

### Data analysis

#### Chirp detection

After applying a fast Fourier transformation to the recorded signal (FFT parameters: window size = 2^12; overlap = 90%), chirps were manually detected from the resulting spectrogram using a fixed analysis window (20 s wide) to scroll through the whole recording. During this process, chirp types within each window were first manually annotated and then matched to the corresponding timestamps using the X-coordinates of the mouse clicks on the FFT plot. Although less precise than what we have previously used (Oboti et al., 2025), the advantage of this method is the speed at which chirps are detected and the accuracy of the annotation. The estimated error (100 ms range) with which timestamps were annotated, is not relevant for the purpose of the behavioral analysis conducted in this manuscript.

#### Statistics on chirp counts

The numbers of chirps produced during the experiments assessing the effect of environmental factors on chirp rate production were compared using Friedman’s test (non-parametric ANOVA for repeated measures) as data were not following a Gaussian distribution.

#### Factor analysis of mixed data - FAMD

Factor analysis was conducted using the R package FactoMiner (“Analyse factorielle de donnees mixtes.” Revue Statistique Appliquee. LII (4). pp. 93-111. Josse and Husson, 2008). Factor analysis of mixed data (FAMD, Figure 2) is equivalent to a principal component analysis adapted to analyze mixed datasets, containing both quantitative and qualitative variables (Pagès 2004) and explore their associations. The FAMD algorithm can be seen as a hybrid of principal component analysis (PCA) and multiple correspondence analysis (MCA): it works like PCA with quantitative variables and MCA for qualitative ones. Quantitative and qualitative variables are normalized in order to balance the influence of each set. A total of 1409 sampled chirps was used. For each chirp, the following qualitative and quantitative variables were considered: allocentric angle, egocentric angle, facing direction (the head-tail direction of the fish), orientation (a broader parameter that did not take into account body polarity), circularity of fish 1 silhouette, circularity of fish 2 silhouette, distance, chirp type.

A first model (3 dimensions, model#1, dim1 17.46%, dim2 15.76%, dim3 10.67%) was made considering all variables listed above. Subsequent models were calculated while progressively reducing the number of variables (down to 3, model#11, dim1 23.17%, dim2 20.4%, dim3 14.35%). At each iteration variables with eigenvalues lower than the mean average contribution were eliminated.

## AI-usage disclosure

The content of this manuscript was drafted, written and edited by the authors. LLM-assisted text analysis was occasionally used to assess paragraph length, rephrasing lengthy or unclear sentences and reduce word count. AI-assisted tools were also used for spell-checking and reference formatting.

## Acknowledgements

We are very grateful to Ina Seuffert, Sebastian Kraft, Helen von Drenkmann, Chelsea Bekaan, Theresa Levison and Lena Born for their help with fish care. Additional thanks to Reiner Dietrich (Humboldt Universiät zu Berlin) and Matteo Borri (Robots Everywhere), for providing technical help. Research funding was provided by the Cluster of Excellence NeuroCure and by Humboldt Universität zu Berlin to R.K.. The article processing charge was funded by the German Research Foundation (Deutsche Forschungsgemeinschaft, DFG) - 491192747 and the Open Access Publication Fund of Humboldt Universität zu Berlin.

## Author contributions

L.O. designed the experiments, collected and analysed the data and wrote the first draft of the manuscript. F.P. provided the electric field models, while J.G. conducted the P-unit modeling analysis. F.P. and J.G. prepared the respective figure panels and provided extensive feedback during the manuscript preparation. W.F. and H.v.D. carried out the passive/active distance recordings and contributed to analyzing the respective data. S.A. carried out the experiments in the cluttered environments and contributed to data analysis. C.S. carried out the maze playback experiments and contributed to data analysis. R.K. contributed with discussions throughout the course of the study and provided feedback on the manuscript drafts. This work would have not been possible without the open-mindedness and thoughtful consideration of all those who reviewed this manuscript at all stages.

## Conflict of interest statement

The authors declare no conflict of interest.

## Notes

### Competing Interest Statement

The authors have declared no competing interest.

