## Supplementary Figures and Tables for "The geometry of underwater chirping: insights into signal function"

### Supplementary material - Oboti et al., 2026

(12 supplementary figures - 3 supplementary tables)

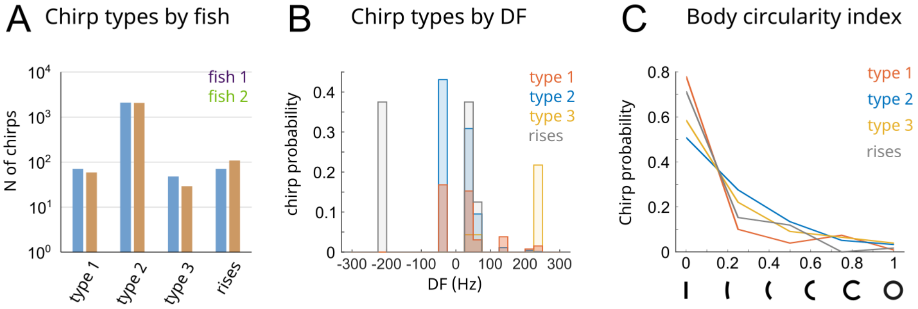



***Figure S1. Chirp categories sampled during paired fish interactions across a tank divider. A)*** *Histograms of cumulative chirp counts relative to fish pairs interacting across a mesh divider. The lack of obvious differences, indicates that chirping was not biased to either side of the holding aquarium (left or right).* ***B)*** *Chirp distribution according to beat frequency or* $\Delta f$*: while smaller chirps tend to be concentrated around lower* $\Delta f$ *values, larger chirps are produced at both lower and higher* $\Delta f$*, but are more abundant than small chirps at higher beat frequencies.* ***C)*** *Chirping occurs mostly when sender fish hold a straight body position. Body posture - estimated using measures of body curvature - has no effect on chirp types (N= 1409 chirps).*

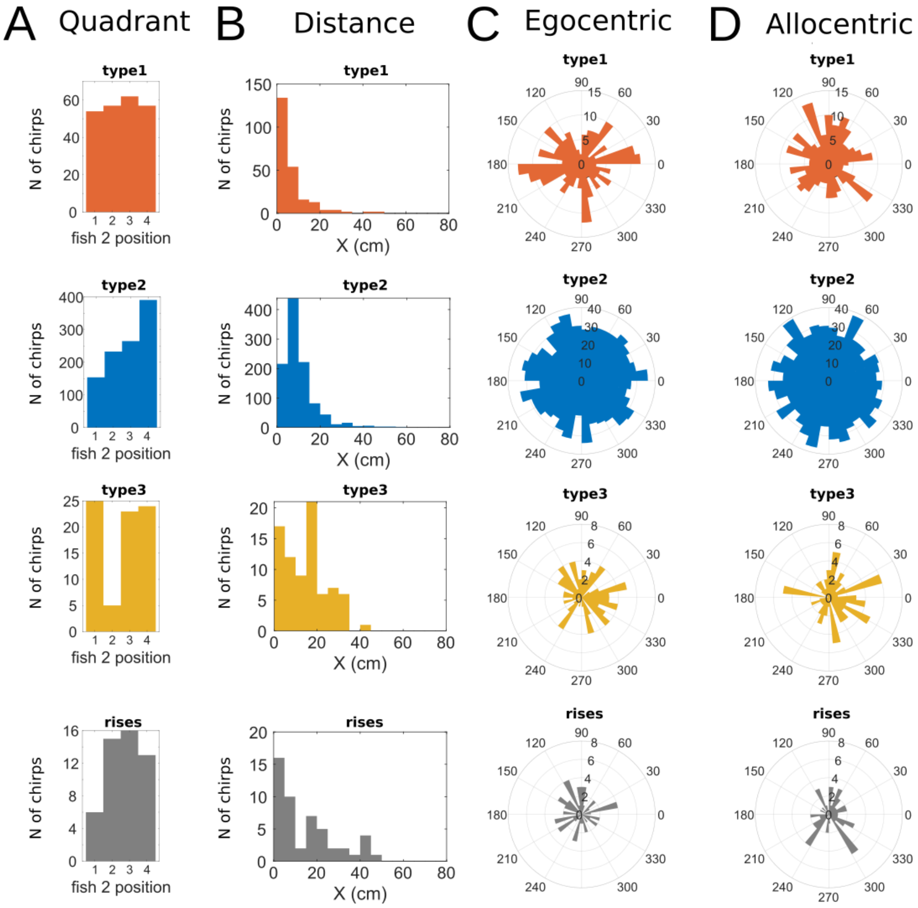



***Figure S2. Relative position of senders and receivers during chirping.*** *Positional data of the chirps recorded from the fish pairs described in Figure 1.* ***A)*** *Cartesian quadrant of the receiver’s location. The numbering is counterclockwise and referred to the head of the fish center as origin. Bias is present only for type 2 chirps, but it could be due to the over-representation of this chirp type in a few individuals.* ***B)*** *Chirping distance may be different for short (type 1 and 2) and long chirps (type 3 and rises): longer chirps are used a slightly larger distances.* ***C-D)*** *Egocentric and allocentric angles calculated for different chirp types indicate potential bias for high frequency chirps (type 1 and 3). The situation is*

*less clear for the other chirp types. Type 2 chirps are typically more abundant and, considering the whole dataset, they do not seem to be emitted at very specific angle ranges.*

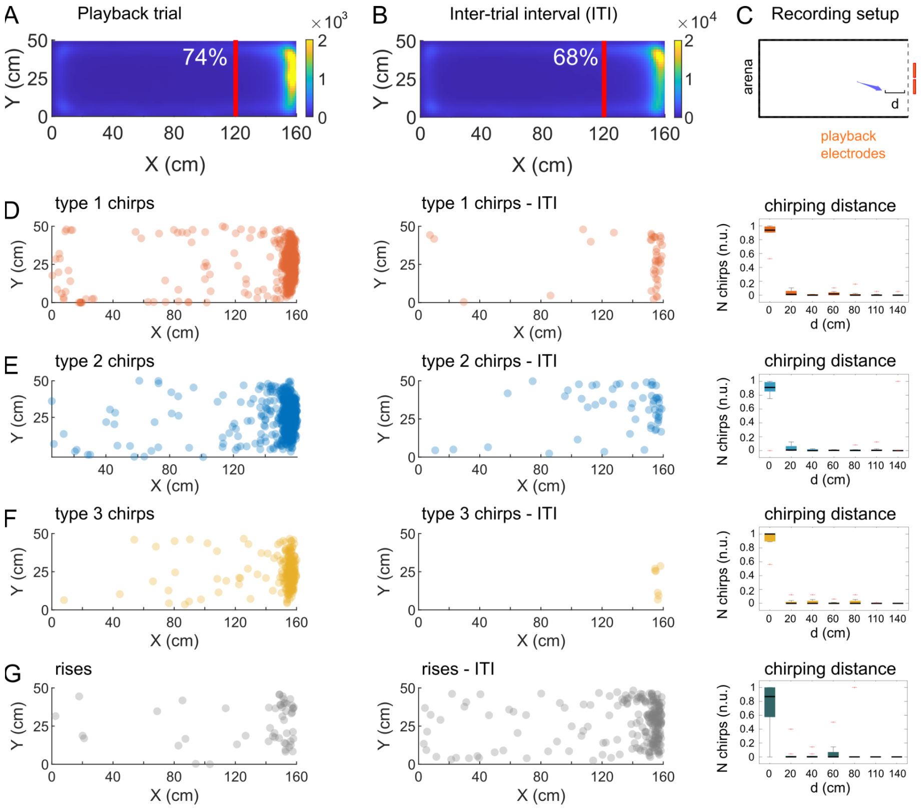



***Figure S3. Chirp distance thresholds in freely swimming fish (playback exp.). A)*** *Fish presence mapped during the course of the playback trials and inter-trial intervals (**B),** in which brown ghosts were allowed to swim freely within a 160 x 50 cm arena, within a 2 x 1 m aquarium. Playback electrodes were placed at either side of the arena (parallel to the tank wall), behind a mesh barrier (**C**). The time spent by fish within the first distance quartile (i.e. 40 cm) from the playback (red lines, corresponding to the lower distance quartile) is indicated in percentage (white number in A,B). Electrode distance was not altered during the trials. **D-G)** Scatter plots showing the chirp locations for different types of chirps produced during payback trials (first column) or inter-trial intervals (ITI, second column). The boxplots on the right show the proportions of chirps produced by brown ghosts at different distances.*

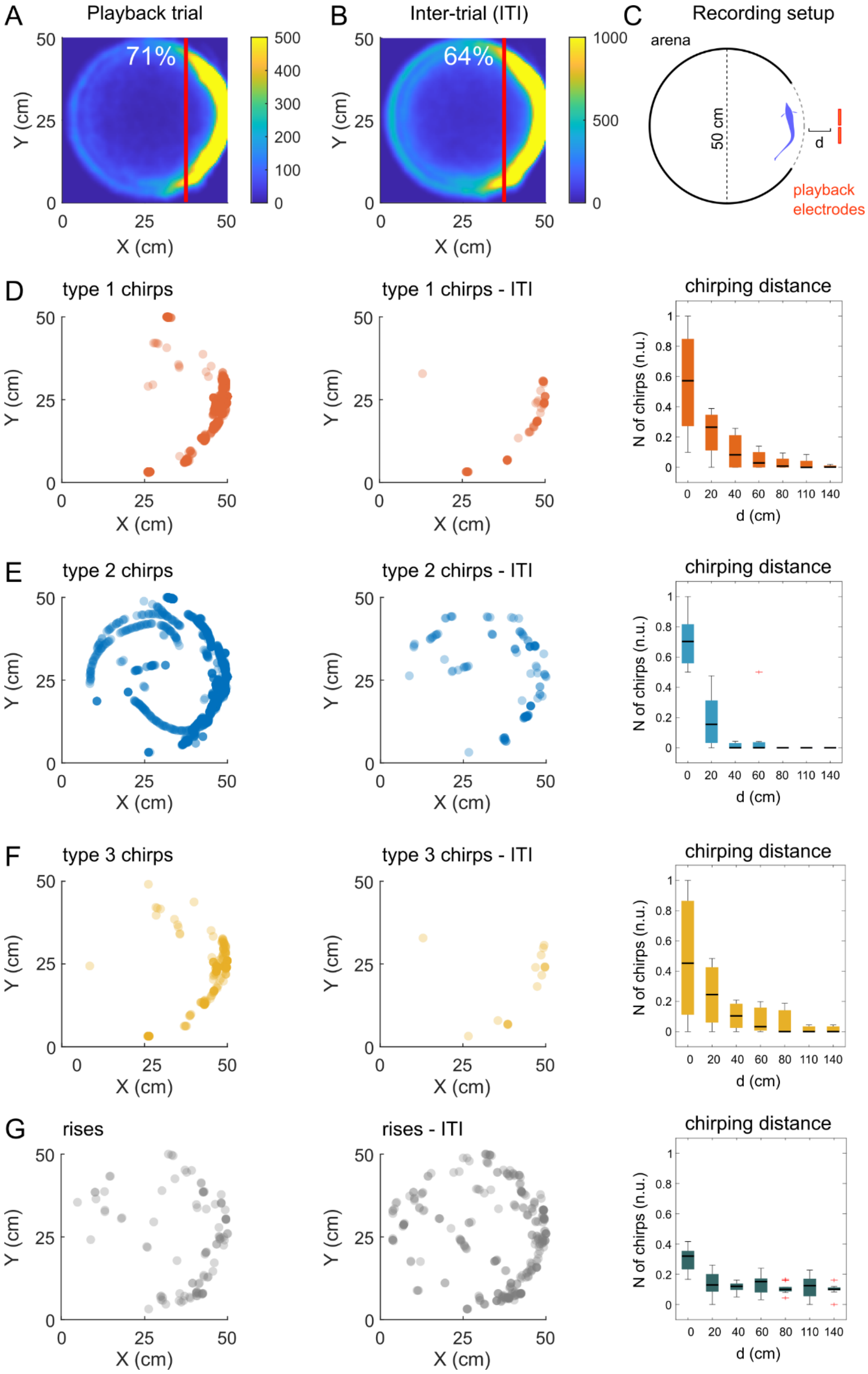


***Figure S4. Assessment of distance threshold for chirping (fish confined to the circular arena). A)*** *Fish presence mapped during the course of the playback trials (and inter-trial intervals,* ***B****). The percentage value indicated (white) refers to the time spent by the fish within the first distance quartile (i.e. 12,5 cm) from the playback side (red line).* ***C)*** *The recording setup consisted of a circular arena (50 cm diameter) with a mesh-covered opening on one side (circa 25 cm wide) behind which playback electrodes were placed at increasing distances: 0, 20, 40, 60, 80, 110 and 140 cm).* ***D-G)*** *Scatter plots showing the chirp locations for different types of chirps produced during payback trials (first column) or inter-trial intervals (ITI, second column). The boxplots on the right show the proportions of chirps produced at the different distances playback electrodes were placed at.*

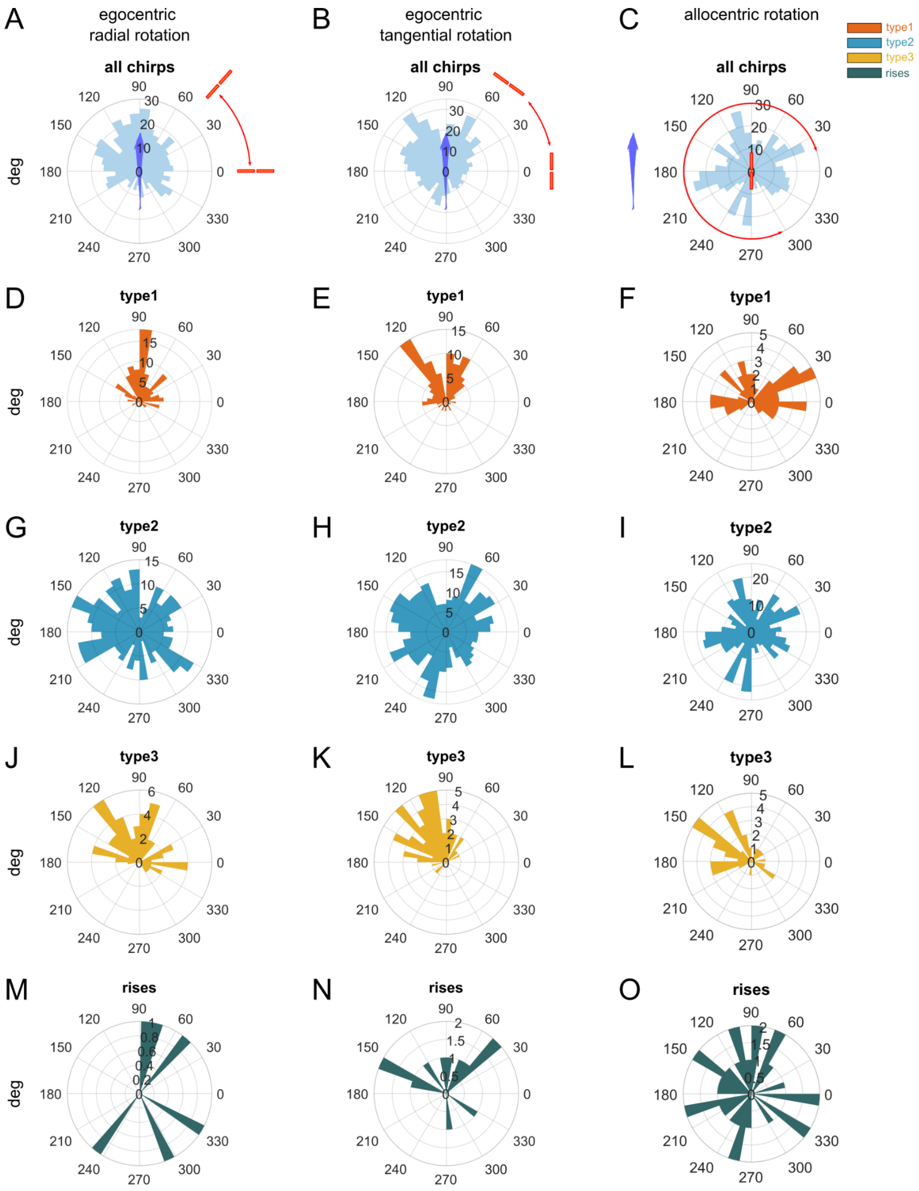


***Figure S5. Effects of target fish orientation on chirping behavior.*** *In all recordings (N = 8), brown ghosts were confined to a mesh tube closed by a silicon lid at the tail end. The polar histograms show the chirps emitted in response to playback electrodes rotating around the center of the fish body. The electrodes are rotated through a stepper motor, suspended over the fish (see methods for details). Electrodes were oriented radially (**A**), tangentially (**B**) or rotating around their own axis 30 cm away from the fish (**C**). The top panels are the same as those used in Figure 4 in the main text. Results from different chirp categories are shown on different rows: **D-F** type 1 (N = 285), **G-I** type 2 (N = 1091), **J-L** type 3 (N = 148) and **M-O** rises (N = 48). Angles are in degrees.*

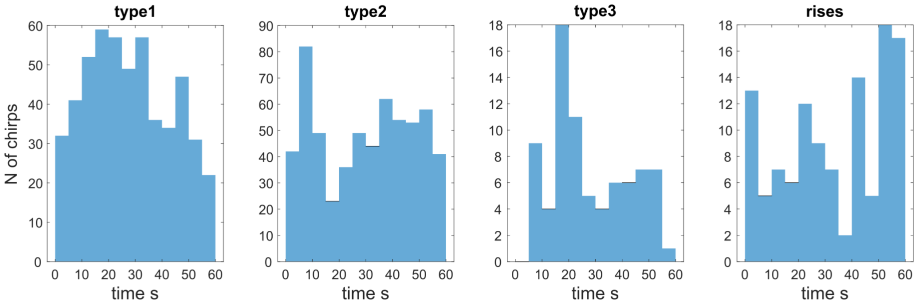


***Figure S6. Peri-stimulus time histograms of chirp onset relative to playback orientation shifts.*** *Orientation changes occurred at 0 and 60 seconds. Chirping increases shortly after orientation changes while a second peak occurs when the fish is aligned with the newly changed dipole axis. This bimodal distribution is differently pronounced for different types of chirps: high frequency chirps (type 1 and 3) peak mainly after direction change. Short low frequency chirps (type 2) have a more even bimodal distribution. Long and low frequency chirps (rises) peak at the two extremes of the playback time window but are also scattered throughout the trial.*

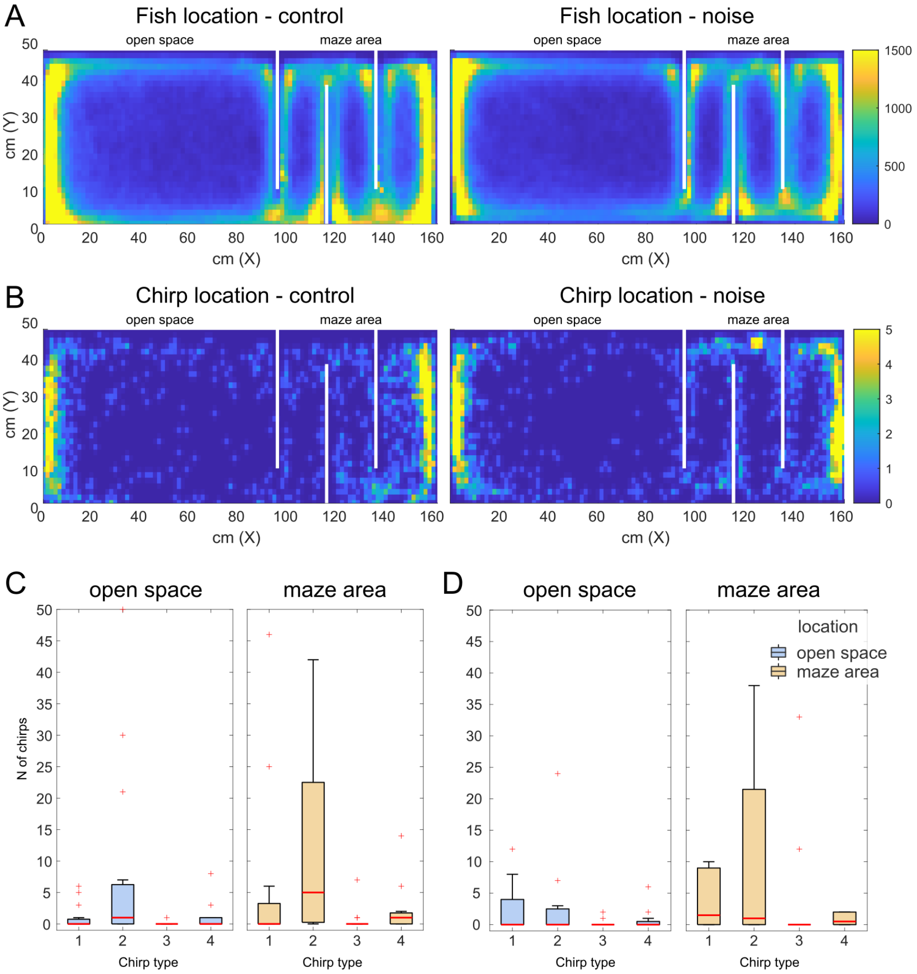


***Figure S7. Effect of electrical noise on forced turn-taking and chirping. A)*** *Heatmaps showing fish locations during trials ($\Delta f$: 0, ±5, ±20, ±50, ±100, ±200 Hz, trial duration = 60 s, inter-trial interval = 120 s). During control trials (N = 14) fish are trying to reach a target EOD source hidden behind a mesh barrier on either side of an the arena. On one side (maze area), plastic barriers are forcing the fish to swim taking turns. The other side is empty allowing fish to swim along the tank walls (open space). During noisy trials, white noise is added to a frequency band corresponding to type 2 chirps (EODf + 5 Hz - EODf + 150 Hz).* ***B)*** *Location of all chirps collectively produced by all fish in either control or noisy conditions (left).* ***C,D)*** *Chirp types emitted in control conditions (**C**; N = 188 36 131 2 19) and in noisy trials (**D**; N = 640 374 197 48 21; control: open space vs. maze area, $p = 0.03$; noise: open space vs. maze area, $p = 0.006$; maze area: control vs. noise, $p = 0.05$). Chirp types are not different within location groups (open space vs. maze area) except for type 2 chirps in the noisy conditions (open space vs. maze, $p = 0.017$).*

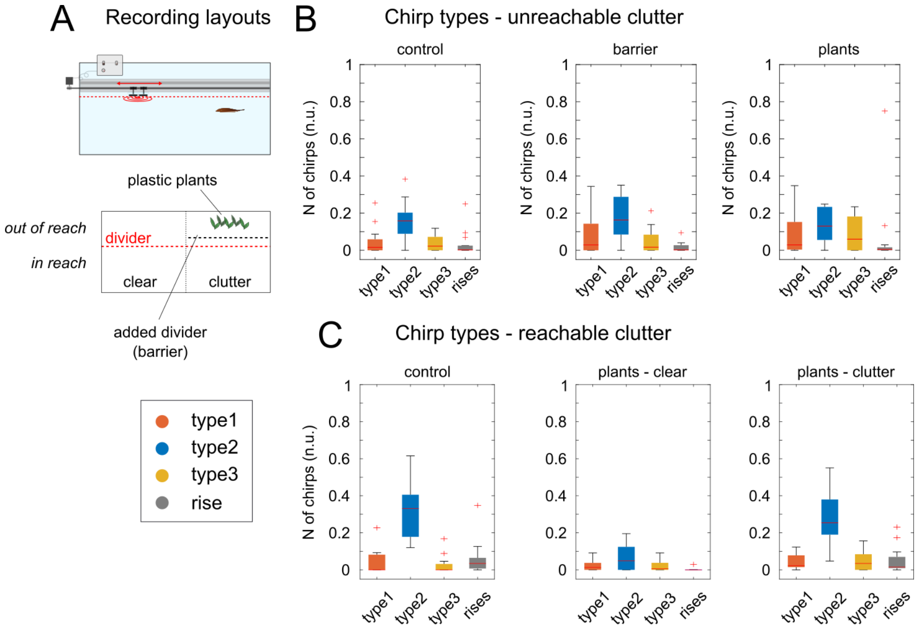


***Figure S8. Access to clutter has no detectable effect on the distribution of chirp types. A)*** *Schematic representation of the recording settings. Clutter is positioned between the playback electrodes and the mesh barrier (unreachable).* ***B)*** *Normalized chirp counts in the 3 different conditions: 1) no clutter, 2) a mesh barrier added to the mesh divider already in place and 3) plastic*

*plants positioned between the divider and the path of the moving dipole. Slightly more type 3 chirps are produced when plants are used (n.s.). This effect could be simply a result of the lower amount of type 2 chirps emitted. **C)** Normalized chirp counts triggered by clutter added on the fish side (reachable). Chirp counts are sorted based on whether they are produced on the cluttered side or not. Δf used: ±5, ±50, ±100, ±200 Hz.*

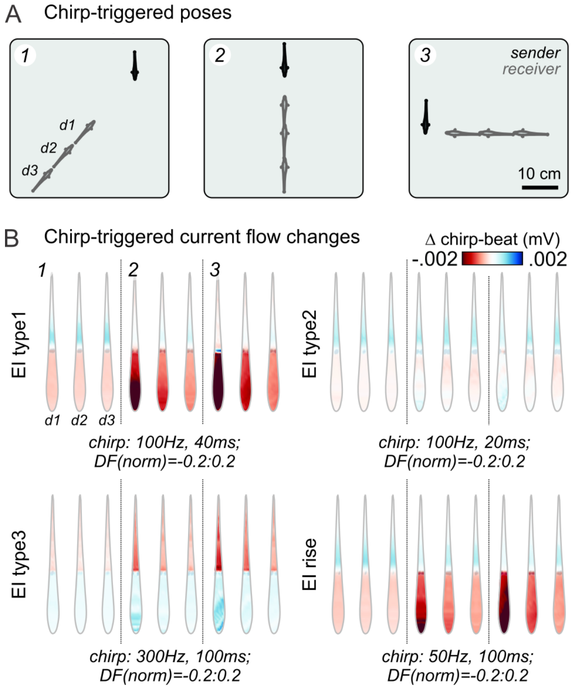



***Figure S9. Visualizing chirp-triggered current changes through electric images. A)** Possible example scenarios in which chirping occurs. For each scenario, the electric images (EIs) resulting from the social interactions are calculated on the sender body **(B)**, to define the range of non-random, chirp-specific effects. In the first scenario, a conspecific is approaching the sender fish (black) from the NE direction, in the second the receiver fish approaches frontally, in the third from the left side. Chirp-induced changes in current flow are calculated by subtraction from normalized EIs induced by the beat alone (beat frequency is normalized across a wide DF range, i.e. ±155 Hz, for EOD sender = 778 Hz). These differential EIs are visualized for four different chirp types. Chirp parameters are shown under each panel. EIs are calculated from simulated theoretical data of two 10 cm long fish (Pedraja et al., 2014). Note how chirps are most effective (see the extent of Δ chirp-beat coded by color intensity) for the second and third poses (frontal and lateral approach). These are also the conditions in which higher chirp rates are observed (**Figure 5**). The opposite is true for the first case (diagonal orientation). In addition, different chirps can exert different effects at the same location (e.g., type 1 vs 3).*

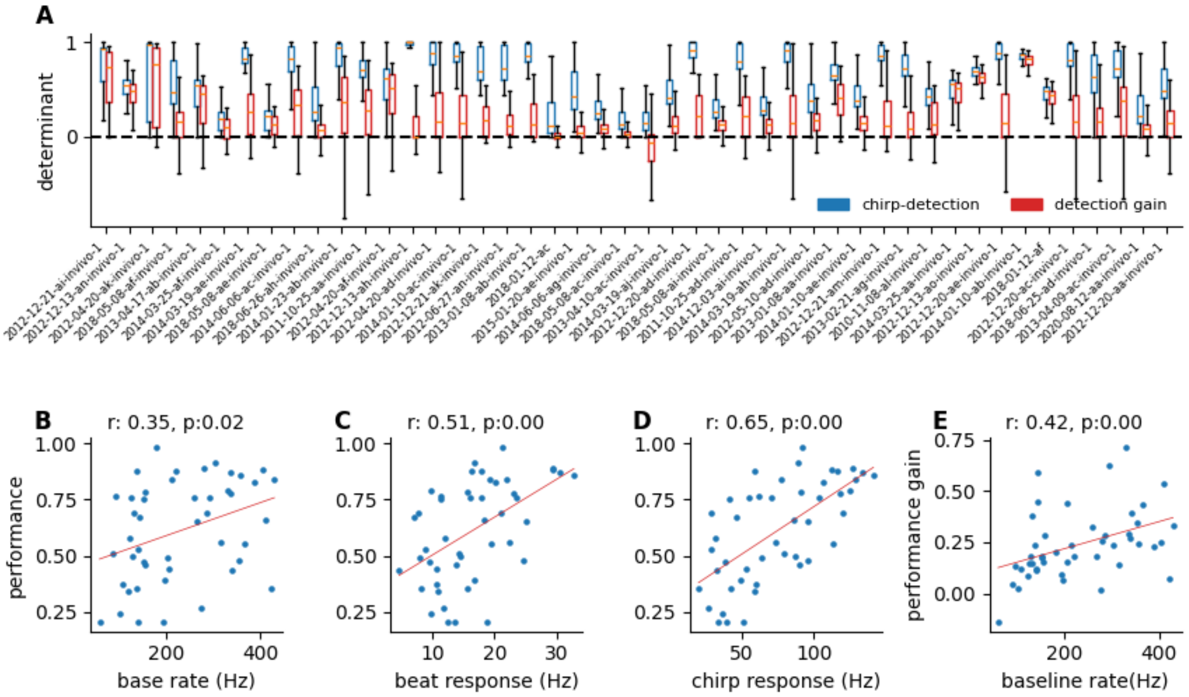



***Figure S10. High variability in foreign fish detection across model neurons. A)** P-unit models that were individually fitted to different recorded P-units (Barayeu et al., 2023; see abscissa labels) were used to estimate*

*foreign fish detection performance. Detection performance is given by the determinant estimated from the ROC analysis (see methods) based on the comparison of spontaneous activity without foreign fish and the response to a beat or a self-generated chirp in the presence of a second animal. Red boxplots show the difference between detection performance estimated from the beat and the chirp-responses. **B-D)** Correlations of cellular response properties and detection performance in baseline conditions and in response to plain or chirping beats. Red line is the linear regression, r and p denote the Pearson correlation coefficient and the p-value, respectively. **E)** Correlation of the performance gain and the baseline firing rate. General observation: stronger responses lead to better detection performance.*

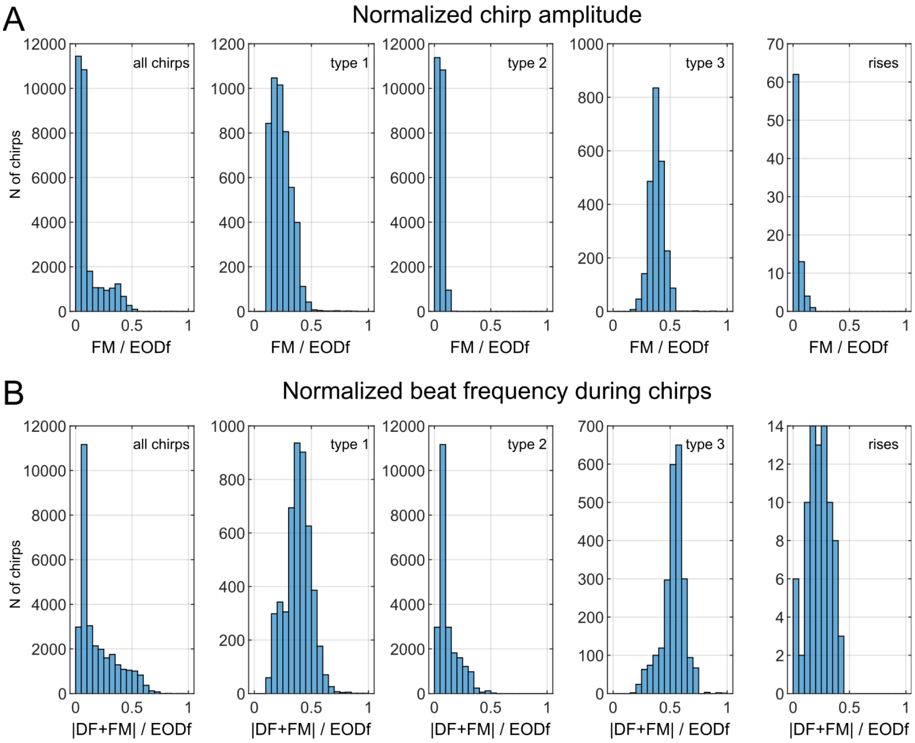



***Figure S11. Normalized chirp amplitudes and beat frequency shifts. A)** Amplitudes of chirp FM normalized on sender EOD frequency (i.e. chirp FM / EODf). Most chirps modulate the carrier frequency by a small fraction of its value. Whereas larger chirps may reach half of it, interestingly, on average chirps do not push the carrier frequency beyond this limit. **B)** Chirps transiently shift beat frequency (Δf or DF) within P-unit tuning range: while small chirps shift it towards optimal response ranges - high frequency chirps (type 1 and 3) exert opposite and complementary effects (see Figure 1J in Barayeu et al., 2023). DF shifts are normalized on EODf.*

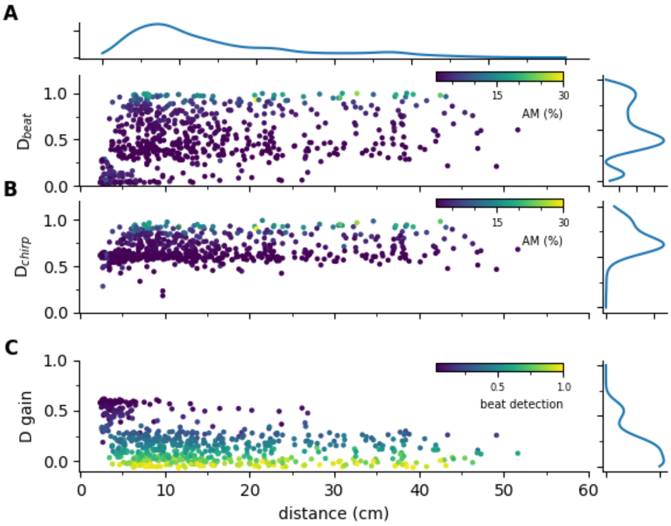



***Figure S12. Receiver fish detection depends on the strength of the AM. A)** Detection performance (Dbeat) based on the beat response as a function of the inter-fish distance at the time of the chirp. Each dot represents the average performance across all simulated cells and all body locations for each behaviorally observed chirp. The color code denotes the strength of the local AM for the particular chirp. Bright colors indicate strong AMs. Top and right plots are the pdfs of the distances (top) and the detection performances. **B)** Receiver fish detection based on the chirp response Dchirp. **C)** The gain in detection performance due to chirping. **Note:** The color code now represents the detection performance under beat conditions.*

***Table S1**: P-unit performance in chirp/beat discrimination. Determinant classes: 0.0 <= low <= 0.33 < medium <= 0.66 < high <=1.0.*

| beat\chirp | low | medium | high | sum |
| --- | --- | --- | --- | --- |
| low | 10 | 12 | 6 | 28 |
| medium | 0 | 2 | 9 | 11 |
| high | 0 | 0 | 7 | 7 |
| sum | 10 | 14 | 22 | 46 |

***Table S2**: P-unit performance gain through chirping. Determinant classes as above (Table S1). Gain classes: -0.33 < loss <= 0.0 < low <= 0.33, 0.33 < medium <= 0.66, 0.66 < high <=1.0.*

| beat\gain | loss | low | medium | high | sum |
| --- | --- | --- | --- | --- | --- |
| low | 1 | 15 | 9 | 3 | 28 |
| medium | 0 | 8 | 3 | 0 | 11 |
| high | 0 | 7 | 0 | 0 | 7 |
| sum | 1 | 30 | 12 | 3 | 46 |

| Experiment | N fish | total | type 1 (%) | type 2 (%) | type 3 (%) | rises (%) | EOD source motion | EOD source distance | Attenuation /Occlusion | Forced turns | Chirp profile |
|---|---|---|---|---|---|---|---|---|---|---|---|
| **chirp map (figure 1)** | 22 | 1409 | 16,32 | **74,02** | 5,46 | 4,19 | moving, static | near | no | no | type2-dominant |
| **dipole rotation (figure 4)** | 8 | 1572 | 18,13 | **69,40** | 9,41 | 3,05 | moving | near | no | no | type2-dominant |
| **maze test - I (figure S7)** | 12 | 496 | 19,56 | **69,96** | 2,02 | **8,47** | static | medium | yes | yes | type2-dominant |
| **passive distance (figure 3)** | 11 | 5969 | **32,28** | 52,40 | 6,60 | **8,71** | static | near, medium, far | yes | no | type1-enriched |
| **crossed playback (figure 5)** | 9 | 1303 | **39,68** | 45,51 | 5,99 | **8,83** | static | near | yes | yes | type1-enriched |
| **maze test - II (figure S7)** | 12 | 640 | **58,44** | 30,78 | 7,50 | 3,28 | static | medium | yes | yes | type1-enriched |
| **active distance (figure 3)** | 10 | 1765 | **35,47** | 46,06 | **15,52** | 2,95 | static | near, medium, far | no | no | type1,3-enriched |
| **motion + clutter (figure 6)** | 22 | 3131 | 28,78 | 44,81 | **23,12** | 3,29 | moving | medium | yes | yes | type3-enriched |

***Table S3. Chirp-type composition across experimental conditions.***
*For each experiment, the figure in which it is presented, the number of fish, total number of chirps, as well as the relative proportion of different chirp types in percentage are provided using the data listed in the methods section (Table 1). Experimental conditions are reported descriptively to highlight potential associations between chirp composition and sensory or behavioural context. Percentages are calculated from pooled counts across fish and should be considered exploratory. The relative amount of each chirp type is color-coded in blue, mapping the chirp type composition of each experiment. Experiments are grouped by similarities in their chirp profile: type 2-dominant (criterion: type 2 ≥ 60%), type 1-enriched (criterion: type 1 > 30%), type 3-enriched (criterion: type 3 > 10%). The four columns on the right describe the behavioural context of each experiment, as a working hypothesis rather than a validated assessment: whether the EOD source was moving ot not, whether the fish was mostly far from the target, whether it was forced to reorient (or take turns), and whether the playback signal was subject to abrupt losses due to attenuation or occlusion of the EOD signal. The purpose of this table is not to suggest different function for different chirp types, but to highlight the presence of correlations - partially unexplored - between chirping, locomotion and electric field geometry. Totals are pooled across experiments: total N fish = 106, total N chirps = 16285.*
